# Lack of cortical travelling waves in wide-field calcium imaging

**DOI:** 10.64898/2026.12.29.777236

**Authors:** Ariel Rom, Lena Kreines, David Kain, Pablo Blinder, Mark Shein-Idelson

**Affiliations:** School of Neurobiology, Biochemistry, and Biophysics, Tel Aviv University, Tel Aviv, Israel; Sagol School of Neuroscience, Tel Aviv University, Tel Aviv, Israel

## Abstract

Travelling waves are widely reported in mesoscale cortical activity and are thought to support sensory and cognitive functions. However, cortical circuits are modular, and sequential activation of discrete modules can produce spatiotemporal patterns resembling travelling waves, resulting in misclassification. We developed an algorithm that identifies travelling waves by assessing wavefront structure and the temporal coherence of propagation. Using synthetic datasets, we demonstrate that it differentiates between travelling waves and sequential modular activations, and remains robust across acquisition parameters and noise levels. Applying it to wide-field calcium imaging in awake mice, we show that travelling waves are scarce in both spontaneous and sensory-evoked cortical activity. This result holds in independent, publicly available datasets spanning sampling rates and calcium indicators. In contrast, our algorithm faithfully identifies travelling waves under anaesthesia in voltage imaging, in pathological conditions during spreading depression, and in developing retinas *ex vivo*, further strengthening its validity. Together, these findings challenge the view that travelling waves are a ubiquitous component of mesoscale cortical dynamics.

## Main

Understanding cortical computations requires resolving the nature of mesoscale cortical dynamics^1^. A widely reported feature of mesoscale activity is travelling waves^2–14^, characterized by a spatially coherent front of increased neuronal excitability that propagates across the cortex. Such waves have been found to initiate in different cortical regions^4,5^, span spatial and temporal scales^6,15^, and exhibit diverse propagation profiles (e.g. radial, planar or spiral patterns)^7,8,15^. While the functional role of such waves remains unclear^9^, they have been suggested to enhance information transmission and to support large-scale integration of sensory^5,10,11^ or cognitive processes^12,13^.

The large-scale and continuous propagation of cortical waves^15^ contrasts with the modularity of cortical connectivity observed across spatial scales^16–18^. Correspondingly, local activity is often restricted to specific cortical regions (e.g. somatosensory cortex), subregions (specific barrel), or groups of regions^19,20^. Such segregated architectures and activity profiles offer computational advantages^18,21^ and their violation is linked to pathological conditions (e.g. epileptic seizures)^22^. Thus, maintaining a regulated balance between segregated activation and propagation is important for normal function^23,24^. However, how prevalent travelling waves are relative to sequential, spatially confined, modular activations has not been systematically addressed, and the conditions favouring each pattern remain unknown.

Addressing this is hindered by limitations of both the measurement modality and analytical approach used^25–27^. Cortical travelling waves are often identified by low spatial resolution methods such as EEG^15,25,28^. However, these methods integrate activity from large areas due to volume conduction, smearing spatial excitability^25,27^. Techniques such as voltage-sensitive dye (VSD) imaging and genetically encoded voltage indicators collect information from more localized regions, but are strongly influenced by subthreshold potentials, spatially extending activity measurements beyond the location of spiking neurons^29–31^. Wide-field calcium imaging, although partly influenced by neuropil contributions and subthreshold calcium activity^1,32^, is more closely associated with suprathreshold neuronal dynamics^31^.

However, improved spatial resolution alone does not resolve a fundamental analytical ambiguity: sequential modular activations can resemble travelling waves^25–27^ (Fig. 1a vs g), despite reflecting distinct underlying spiking dynamics (Fig. 1c vs i). Phase latency analysis can distinguish a travelling wave from a single modular activation^8^, but fails to do so when two or more modules are sequentially activated^25,26^. Similarly, commonly used optical flow methods^2,3,33,34^ can produce smooth directional fields during sequential modular activations (Fig. 1g), potentially leading to their misclassification as travelling waves. Thus, given the widespread occurrence of modular components in mesoscale cortical activity patterns^35,36^, commonly used analytical methods may fail to distinguish these dynamics from travelling waves. These limitations call into question the widespread reports of travelling waves in wide-field calcium imaging^2,4,6,37,38^. To address this limitation, we developed a framework to distinguish travelling waves from sequential modular activations. We applied it to cortical calcium recordings to reveal the lack of travelling waves (Fig. 2) and to synthetic data (Fig. 3) to strengthen its validity. Finally, we assessed the prevalence of coherent wave propagation across multiple calcium and voltage imaging datasets, under pathological conditions and anaesthesia, and in developing tissue (Fig. 4).

**Figure 1.**
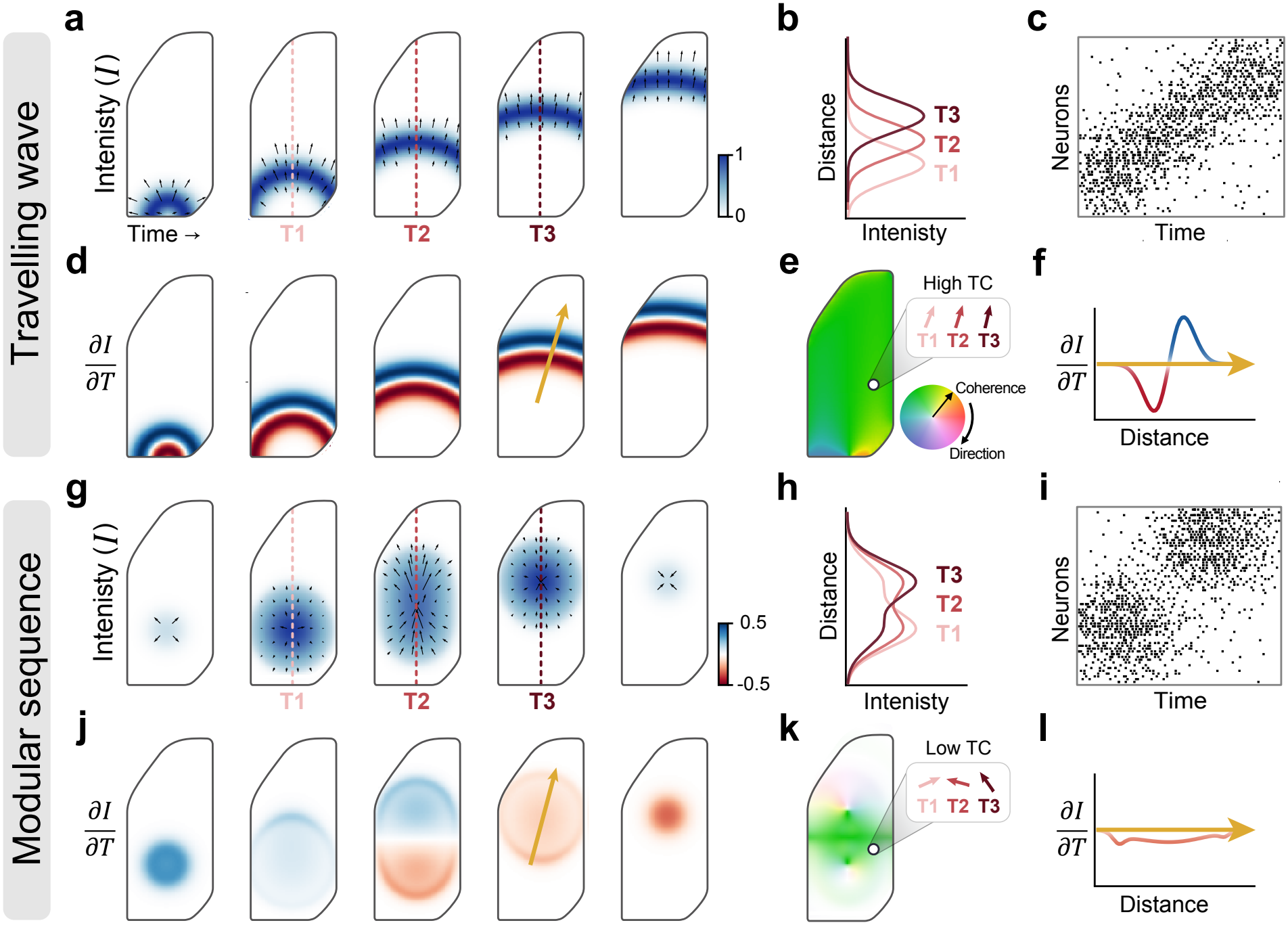
Distinguishing travelling waves from sequential modular activations. **(a)** Schematic illustration of a radial wave of activity (blue) propagating along the anteroposterior axis over time (left to right), with corresponding optical flow vectors (black arrows). **(b)** Activity profiles along the dashed lines in (a) at three time points (T1–T3). **(c)** Schematic raster plot of spiking activity along the anteroposterior axis. **(d)** Temporal derivative of the activity in (a). **(e)** Spatial distribution of flow directions (hue) and temporal coherence (TC, saturation) across the event. The inset illustrates the directional consistency of vectors at a representative location across three time points. **(f)** Spatial profiles of the temporal intensity derivative along the direction of propagation (orange arrow in (d)), revealing the characteristic wavefront signature of a travelling wave: a negative local minimum followed by a positive local maximum. **(g–l)** same as (a–f) but for sequential activation of two spatially separated cortical subregions along the anteroposterior axis. Although both the travelling wave (a,b) and sequential activation (g,h) appear to propagate from posterior to anterior, they differ fundamentally in their underlying spiking dynamics (c vs i), temporal coherence of flow vectors (e vs k) and spatial profiles of the temporal derivative (f vs l).

**Figure 2.**
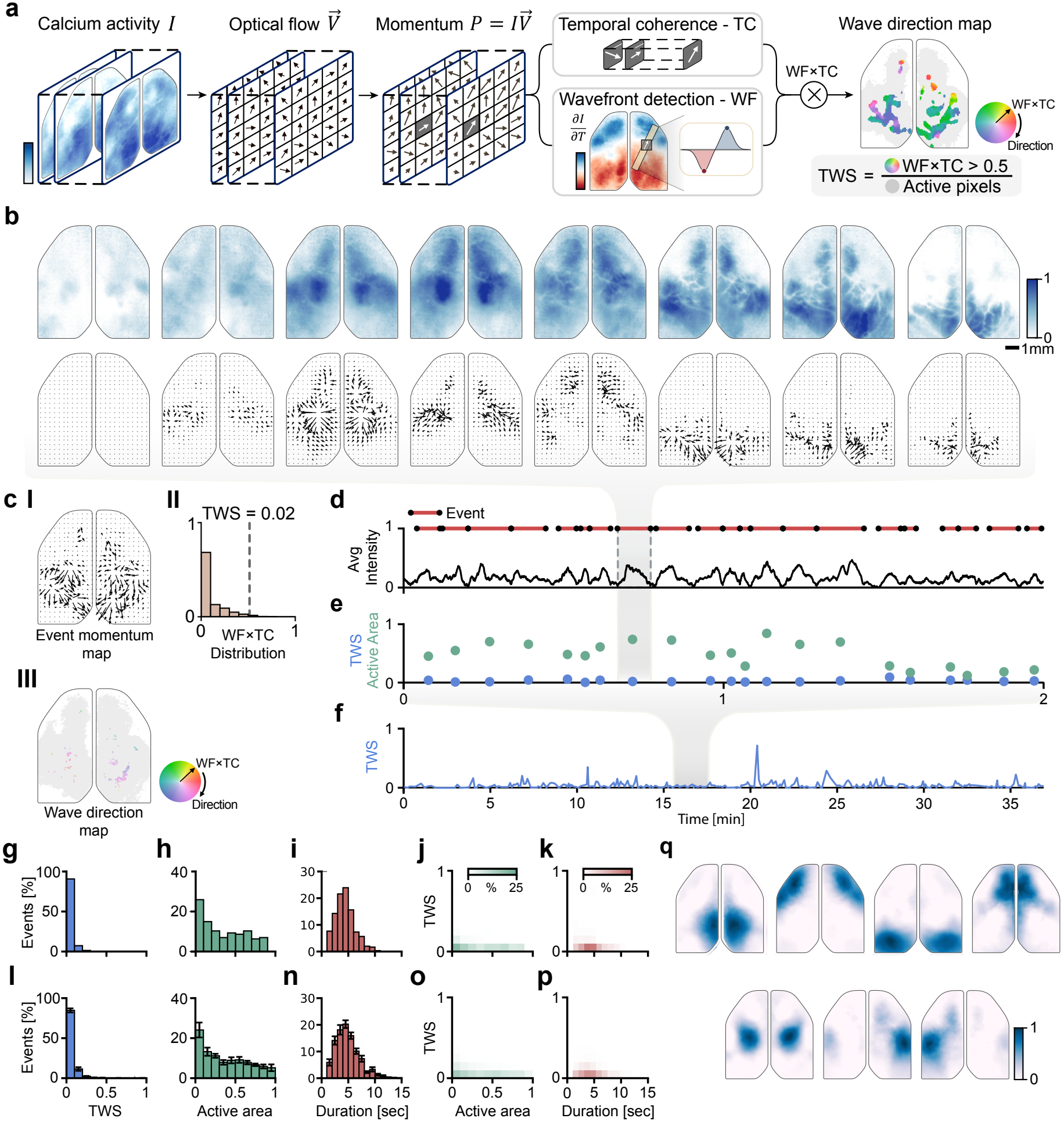
Lack of travelling waves in spontaneous cortical activity measured by wide-field calcium imaging. **(a)** Schematic of the wave detection algorithm. Activity intensity (*I*) represents normalized ΔF/F calcium signals. The optical flow field 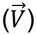 was multiplied pixel-wise by *I* to generate the *momentum* field 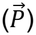. Temporal coherence (*TC*) and wavefront detection (*WF*) values were computed and the travelling wave score (*TWS*) was calculated as the fraction of active pixels with *WF* × *TC* > 0.5. In the wave direction map, pixels satisfying this criterion are coloured according to their propagation direction (hue) and *WF* × *TC* value (saturation), with the remaining active pixels shown in grey. **(b)** Time lapse of a representative spontaneous activity event (top: *I*, bottom: 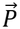). Activity is characterized by local epicenters that initially grow in size and gradually return to baseline. **(c)** Wave analysis for the event in (b): **(I)** Event momentum map, **(II)** distribution of *WF* × *TC* values across active pixels and **(III)** Wave direction map. The event exhibited a low *TWS* (0.02). **(d)** Segmentation of calcium activity into events. Spatially averaged intensity *I* over time (black) with red lines indicating detected events and black dots marking their onset and offset. The shaded area marks the event in **(b–c). (e)** *TWS* (blue) and active area (green) for the events segmented in (d). **(f)** *TWS* across all events in the recording. The shaded area corresponds to the event shown in (d). **(g–i)** Distributions of (g) *TWS*, (h) active area, and (i) event duration across the events in the recording shown in (f). **(j–k)** Joint distributions of *TWS* and active area (j) or event duration (k) with colour indicating the percentage of events per bin. **(l–p)** Same as **(g–k)** but across all recordings (N=3,027 events, pooled from n=10 mice). **(q)** Seven spatial motifs identified by non-negative matrix factorization (NMF) of event-averaged cortical activity maps.

**Figure 3.**
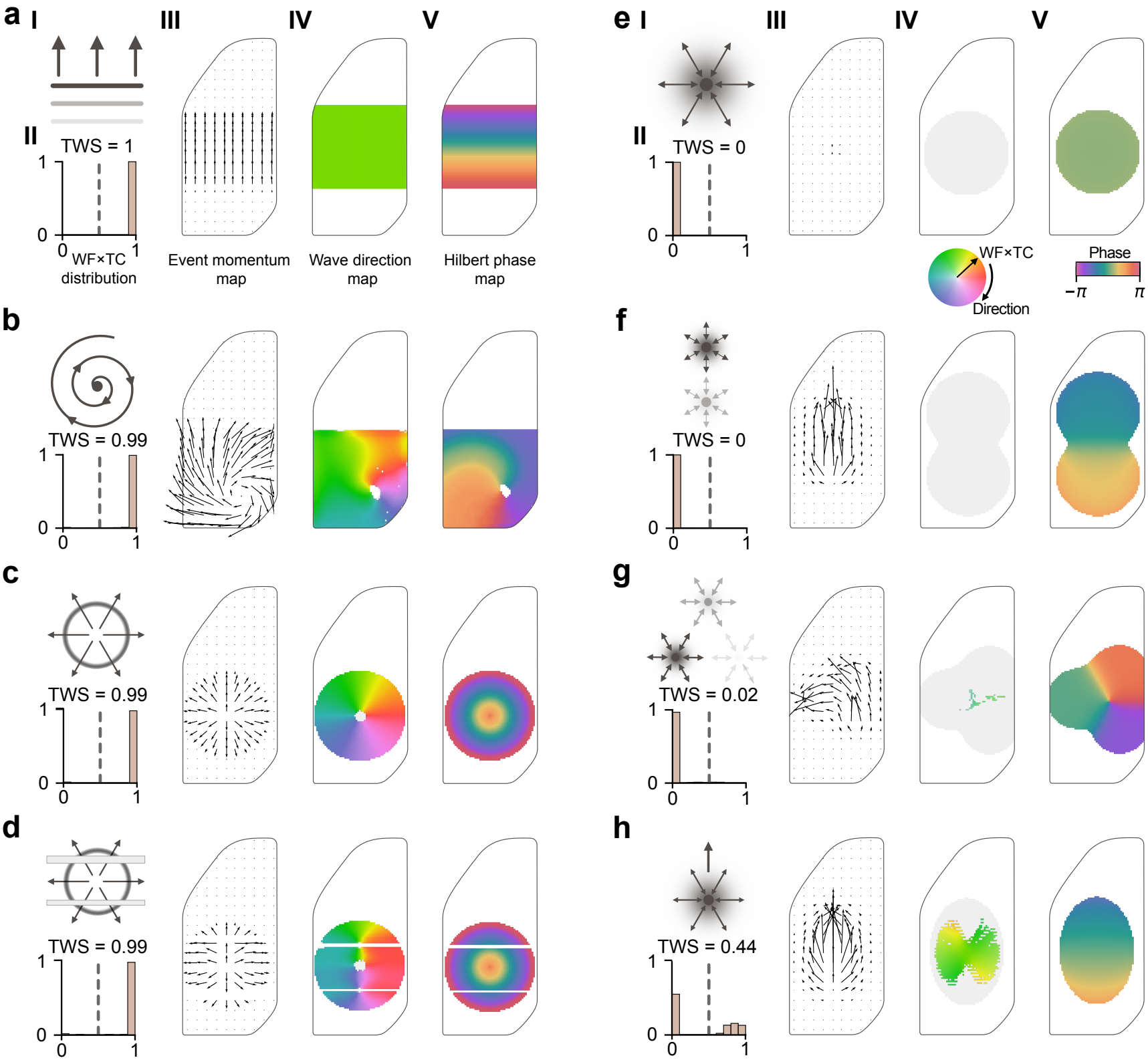
Distinguishing travelling waves from sequential activations in synthetic data. Synthetic activity patterns were generated to evaluate the performance of the wave detection algorithm and phase analysis across travelling waves (a–d, h), stationary activation (e) and sequential modular activations (f,g). For each pattern, panels show: **(I)** Activity schematics. **(II)** Distribution of *WF* × *TC* values across active pixels of the event. **(III)** Event momentum map. **(IV)** Wave direction map. Grey pixels indicate active area, coloured pixels indicate pixels with *WF* × *TC* > 0.5, and hue represents propagation direction (see (e) for colour bar). **(V)** Hilbert-phase map of the activity following mean subtraction for all patterns except (g), for which 2–8 Hz bandpass filtering was applied instead (see (e) for colour bar). **(a)** Plane wave. **(b)** Spiral wave. **(c)** Radial wave. **(d)** Radial wave with spatial gaps mimicking signal obscuration by pial vessels. **(e)** Stationary Gaussian activation with increasing and subsequently decreasing intensity. **(f)** Two sequentially activated Gaussians. **(g)** Three sequentially activated Gaussians arranged at the vertices of a triangle. **(h)** A single moving Gaussian characterized by an initial rise, followed by constant-velocity propagation and subsequent decay.

**Figure 4.**
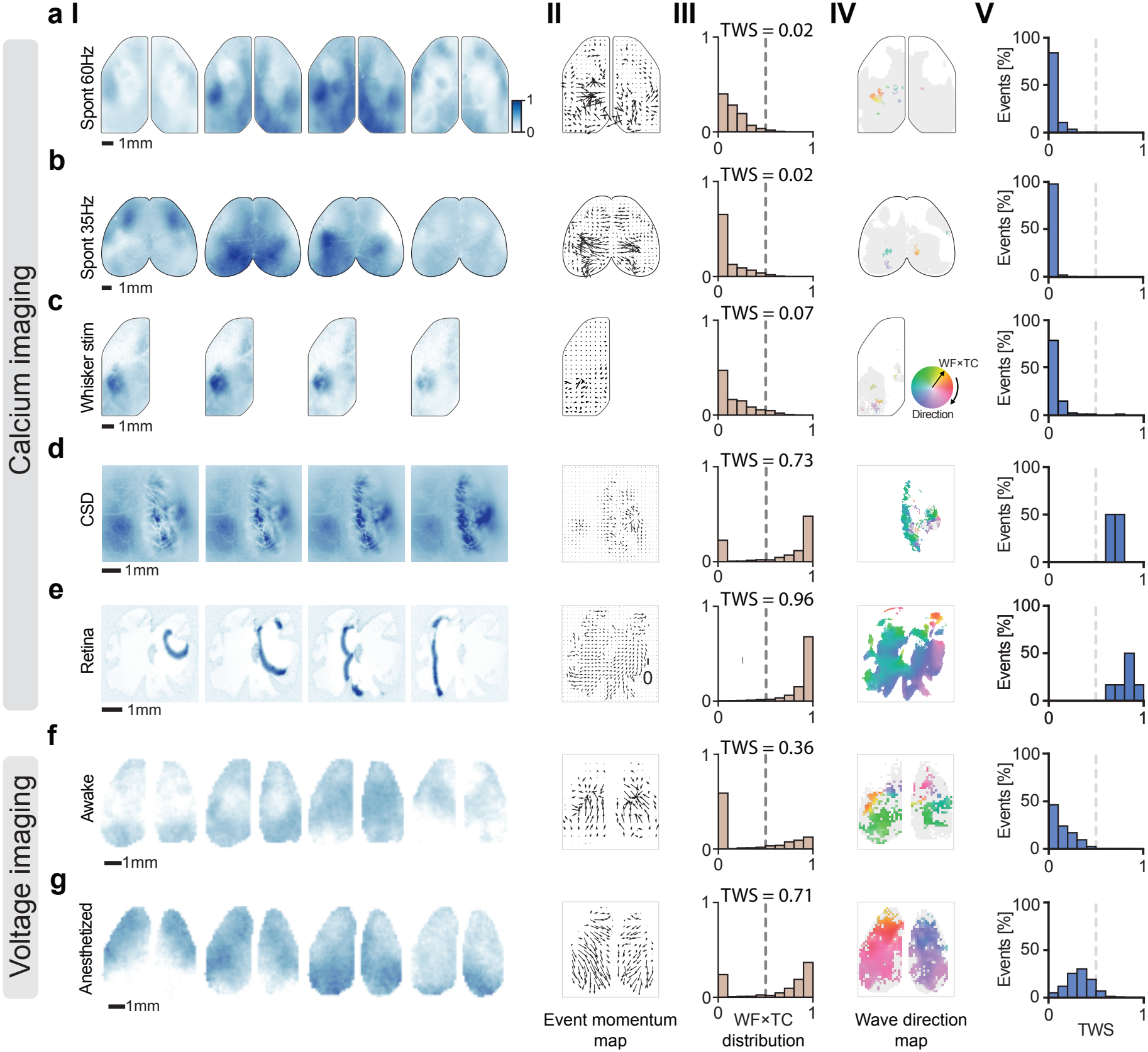
Travelling waves are largely absent in independently acquired cortical datasets and in sensory-evoked responses but prominent during cortical spreading depression, anaesthesia and in developing retinas. **(a)** Quantification of travelling waves in an independently acquired wide-field calcium imaging dataset (n=4 mice, N=568 events) with high (60 Hz) sampling rate. **(I)** Representative activity snapshots. **(II)** Event momentum map. **(III)** Distribution of *WF* × *TC* values across active pixels. **(IV)** Wave direction map and **(V)** distribution of *TWS* across all events pooled from all experiments. **(b-g)** Same as (a) but for **(b)** an independent calcium-imaging dataset of spontaneous cortical activity (n=4 mice, N=4,395 events) acquired using a jGCaMP8m indicator at 35 Hz^2^. **(c)** Whisker-evoked cortical responses (n=10 mice, N=80 events) recorded using GCaMP6s at 25 Hz. **(d)** Cortical spreading depression using GCaMP8m decimated to 6.25 Hz (two events). **(e)** Developing retina *ex vivo*, recorded with calcium imaging at 10 Hz^48^ (six events). **(f, g)** Voltage imaging using chiVSFP Butterfly at 150 Hz^3^ in (f) awake mice (n=3, N=2,796 events) and (g) anaesthetised mice (n=5, N=1,874 events).

### A new approach for discriminating travelling waves from modular activations

To overcome the analytical challenge of robustly distinguishing travelling waves from sequences of modular activations, we devised a new approach derived from first principles. We assert that travelling waves obey two fundamental properties: (i) their propagation is spatiotemporally coherent^39^ (Fig. 1e) and (ii) they possess a directional, continuously propagating front^40^ (Fig. 1a, d). In contrast, modular activations are spatially stationary and sequentially recruited (Fig. 1g, h), lack a coherent propagating front (Fig. 1k, l), and exhibit source and sink optical flow patterns (Fig. 1g).

We integrated these principles into an algorithm (Fig. 2a, Methods), which we applied to imaging datasets (Fig. 2b). Specifically, we estimated flow fields 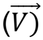 from normalized ΔF/F calcium signals (*I*) using Horn–Schunck optical flow^41^ (Extended Data Fig. 1b). This method imposes a global smoothness constraint that can extend flow estimates beyond the activated area^41,42^. We therefore constructed an intensity-weighted flow field 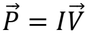, hereafter termed the “*momentum*” field. Intensity weighting attenuates flow vectors in places of low activity, allowing propagation to be assessed primarily within activated cortical areas (Fig. 2b bottom). To assess the two defining properties of travelling waves, we first applied wavefront detection (*WF*) at each pixel in each frame to identify characteristic wavefront signatures along the local propagation direction (Fig. 1f, Extended Data Fig. 2, Methods). To determine whether detected wavefronts were associated with coherent propagation, we computed temporal coherence (*TC*, Fig. 1e, Methods), which quantifies the directional consistency of *momentum* vectors at each pixel across the event.

We defined the *travelling wave score* (*TWS*) as the fraction of active pixels (Methods) with *WF* × *TC* values exceeding 0.5 (Fig. 2a). This provides a bounded score of the prevalence of coherent wave propagation, disambiguating travelling wave dynamics (*TWS* → 1) from non-travelling patterns (*TWS* → 0) including sequential modular activation (as in Fig. 1g). To visualize the spatial distribution and directionality of motion, we summed the *momentum* field 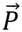 over the event duration to obtain an *event momentum map*, representing the net intensity-weighted motion at each pixel. From this map, we generated the *wave direction map* in which active pixels with *WF* × *TC* > 0.5 were coloured according to their *WF* × *TC* value (saturation) and their event momentum map direction (hue), while the remaining active pixels were displayed in grey. While previous methods have focused on the spatial organization of instantaneous flow fields^3,14,34^, our approach captures both the temporal directional consistency and the spatial wavefront structure of travelling waves.

### Spontaneous cortical activity lacks travelling waves and is dominated by sequences of spatiotemporally segregated activations

We applied our algorithm to analyse spontaneous cortical activity we recorded in awake, head-fixed mice using wide-field GCaMP6s calcium imaging. Calcium signals were characterized by transient increases in activity that varied in both intensity and spatial spread (Fig. 2b, Supplementary video 1). We segregated these activity events (Fig. 2d-red lines; Methods) and characterized their spatiotemporal structure (Fig. 2c) across recordings (n=10 mice; example in Fig. 2d–f). These events exhibited a rich repertoire of spatiotemporally heterogeneous dynamics (Fig. 2b-bottom).

To quantify the degree of wave propagation within each event, we computed *TWS* and generated the corresponding event momentum map and wave direction map (Fig. 2c). For example, the event in Fig. 2b was typified by predominantly low *WF* × *TC* values (Fig. 2c panel II), despite its high activity and *momentum map* values (Fig. 2c panel I). Its *wave direction map* revealed only sparse, spatially isolated pixels with *WF* × *TC* > 0.5 (Fig. 2c panel III), yielding a low *travelling wave score* (*TWS* = 0.02). In contrast, conventional optical flow analysis^2,3,34^, combined with an established flow-pattern classification framework using critical point analysis for identifying travelling waves^3,14,33^, revealed local source, sink and saddle patterns (Extended Data Fig. 1d, e; Methods).

Analysis across the full recording session revealed low *TWS* values (Fig. 2f), with a distribution centred near zero (Fig. 2g), providing little evidence of travelling waves. This finding was consistent across all ten mice (N=3,027 events), with a mean *TWS* of 0.053 (Fig. 2l). To estimate the expected *TWS* and its uncertainty, given the bounded and asymmetric distribution of event scores, we applied Bayesian beta regression (intercept-only model; Methods), yielding a low posterior mean (0.058, 95% credible interval (CrI): 0.056–0.060; Extended Data Fig. 3a). Higher scores were rarely observed (for example, the event at ~20 min in Fig. 2f). However, detailed inspection of this event (Extended Data Fig. 4g, Supplementary video 2) and others, revealed that they reflected spatially isolated locations with high *WF* × *TC* values rather than a coherent wavefront, and detailed analysis showed no propagation (Extended Data Fig. 4). Thus, coherent wave propagation was rare in spontaneous mesoscale cortical calcium activity.

Previous reports suggested that waves can span different portions of the cortex^15^, raising the possibility that spontaneous activity might include a mixture of small modular events and occasional large travelling wave events. We therefore examined whether *TWS* depended on event characteristics. Despite variability in the events’ spatial extent (Fig. 2h,m) and duration (Fig. 2i,n), *TWS* remained consistently close to zero in individual animals (Fig. 2j,k and Extended Data Fig. 5a–j for all individuals) and across mice (Fig. 2o,p). Extending the Bayesian beta regression to incorporate active area, event duration and average intensity (event-property model; Methods) yielded a low mean *TWS* estimate (posterior mean=0.057, 95% CrI: 0.030–0.079; Extended Data Fig. 3a). Thus, the lack of travelling waves is not biased by specific event sizes, durations or intensities.

Integration of spatial and temporal smoothing into wave analysis techniques may result in homogeneous activity gradients that mask regional compartmentalization and promote detection of travelling waves^25^. Specifically, in optical-flow-based methods^2,3,14,34^, increasing the smoothness parameter α results in higher flow field homogeneity (Extended Data Fig. 6a), and may increase travelling waves detection. To test this, we examined how changing α affects conventional flow-pattern classification (Methods) and the *TWS* measure. While in the former, the fraction of plane waves increased with α (Extended Data Fig. 6d, e), *TWS* remained stable and exhibited low empirical and posterior means (intercept-only model) across different α values (Extended Data Fig. 6c, d).

Having found little evidence for travelling waves, we next examined whether propagating mesoscale cortical patterns stem from sequential activation of subregions, corresponding to previous identification of spatial motifs in cortical recordings^19,35,43^. To characterize the spatial organization of spontaneous cortical activity, we applied non-negative matrix factorization (NMF)^44^ to event-averaged activity maps. Consistent with previous analysis, we found localized excitability motifs spanning motor, somatosensory, visual and medial cortical subregions (Fig. 2q). Seven motifs explained >90% of the signal energy on average in held-out mice (Extended Data Fig. 8a,b; Methods), indicating that these patterns generalized across animals. These findings suggest that sequential activation of spatially segregated mesoscale modules may explain spontaneous cortical dynamics.

### Synthetic patterns reveal robust discrimination between travelling waves and sequential modular activations

We next set out to evaluate the sensitivity of our wave detection algorithm, and its susceptibility to noise and compare its performance with other approaches. Previous studies^15,7^ identified three canonical types of travelling cortical waves: plane, spiral, and radial. We therefore simulated these patterns (plane: Fig. 3a, Supplementary video 4; spiral: Fig. 3b, Supplementary video 5; radial: Fig. 3c, Supplementary video 6) alongside sequences of modular activations (Fig. 3e–g) that can be erroneously interpreted as waves^25,26^. Synthetic activity patterns were generated using spatial dimensions, intensity scales and noise levels consistent with the experimental calcium imaging data (Methods). These patterns were analysed using our approach (Fig. 3 panels II-IV) and compared to Hilbert-based phase analysis and flow-pattern classification, two state-of-the-art approaches used to identify travelling waves^2,3,8,14,34^ (Fig. 3 panel V, Extended Data Fig. 9, Extended Data Fig. 10; Methods).

All three travelling wave types produced sharply peaked *WF* × *TC* distributions near 1 (Fig. 3a–c panel II), yielding near maximal scores (*TWS* ≥ 0.99). Their event momentum maps (Fig. 3a–c panel III) reliably recovered the propagation direction, and their wave direction maps revealed spatially continuous regions of coherent propagation (Fig. 3a–c panel IV). Further, *TWS* remained high when spatial gaps were introduced to mimic signal obscuration by pial vessels that can occur in wide-field calcium recordings (Fig. 3d, Supplementary video 7). These results were consistent with Hilbert-phase maps (Fig. 3a–d panel V) which showed gradual and coherent spatial phase gradients that are aligned to the waves’ propagation direction^8^. However, flow-pattern analysis classified the radial wave as a source (Extended Data Fig. 9h, j).

To assess the algorithm’s ability to distinguish travelling waves from non-propagating activity, we modelled a stationary pattern of a single Gaussian whose intensity gradually increased and then decreased (Fig. 3e, Supplementary video 8). This activation yielded *TWS* = 0, with the event momentum map showing near-complete cancellation (Fig. 3e panel III), indicating no net propagation. Consistently, Hilbert-phase analysis revealed no travelling waves as indicated by the spatially uniform phase^8^. However, applying flow-pattern classification to this simulation resulted in the identification of a source (similarly to a radial wave simulation) followed by a sink (Extended Data Fig. 9k–m)^3,14^.

In contrast to the case of a single Gaussian, two sequentially activated Gaussians with distinct spatial and temporal centres (Fig. 3f, Supplementary video 9) were misclassified as plane waves by flow-pattern analysis applied to both activity intensity and Hilbert-phase maps (Extended Data Fig. 9r,t). The latter exhibited spatially continuous phase gradients, resembling those of a travelling wave (Fig. 3f, panel V vs Fig. 3a, panel V; Supplementary video 10). Indeed, we analytically demonstrated that Hilbert-phase profiles increase monotonically between Gaussian centers (Supplementary Information 1, Propositions 1,2; Extended Data Fig. 11a–c). This spatial continuity promotes flow-field homogeneity between activation centers when optical flow is applied to the Hilbert-phase maps, contributing to their misclassification as plane waves (Extended Data Fig. 9s,t). Although the event momentum map suggested propagation from the first to the second activation site (Fig. 3f panel III), the lack of detected wavefronts resulted in uniformly zero *WF* × *TC* values (Fig. 3f panel II). Consequently, *TWS* was 0, correctly identifying the absence of a travelling wave. Notably, a moving Gaussian combining stationary and propagating components produced event momentum maps, Hilbert-phase maps and phase-latency profiles qualitatively similar to those of the two sequential Gaussians (Fig. 3f,h, panels III,V; Extended Data Fig. 11a,d; Supplementary Information 1, Proposition 3). Nevertheless, *TWS* captured the propagating component, yielding an intermediate score of 0.44 (Fig. 3h, Supplementary Video 13). Together, these findings highlight the advantages of *TWS* over conventional flow-pattern classification in distinguishing travelling waves from sequential modular activations, while quantifying the prevalence of coherent propagation within an event rather than merely determining its presence or absence.

To determine whether sequential modular activations could generate apparent waves with more complex spatial patterns, we extended the model to three Gaussian activations arranged at the vertices of a triangle and activated sequentially (Fig. 3g, Supplementary video 11). This static spatial configuration resulted in rotational patterns in the event momentum map (Fig. 3g panel III) and, following narrowband filtering commonly applied in previous studies^2,3,8,14^, in the Hilbert-phase maps (Fig. 3g panel V; Supplementary video 12). Notably, implementing a recently used^2^ rotating wave detection algorithm on these synthetic patterns results in the identification of waves (Extended Data Fig. 10c, d). In contrast, *WF* × *TC* values were predominantly zero, yielding a low *TWS* of 0.02 (Fig. 3g panel II), and the wave direction map showed no coherent propagation (Fig. 3g panel IV). These findings suggest that sequential modular activations of three subregions may underlie the detection of rotating wave patterns in cortical activity using conventional analysis.

To determine whether the low *TWS* values observed in spontaneous cortical activity depended on threshold selection, we varied the pixel-wise *WF* × *TC* threshold and the variance threshold (σ) across recordings from all ten mice. Mean *TWS* remained low around the selected *WF* × *TC* threshold of 0.5 (Extended Data Fig. 7a). Notably, even as the threshold approached zero, the mean *TWS* remained well below unity, reflecting the absence of detectable wavefronts across a substantial fraction of the active pixels. Increasing the variance threshold generally increased TWS (Extended Data Fig. 7a) while reducing the active area (Extended Data Fig. 7b). Together, these analyses indicate that the low prevalence of coherent wave propagation is not solely attributable to the selected detection thresholds.

We next evaluated the ability of the TWS across a broad range of spatiotemporal parameters and imaging conditions (Methods). Plane and radial waves consistently yielded higher *TWS* values than sequential Gaussian activations (Extended Data Fig. 7c). Notably, mean TWS remained low even at spatiotemporal separations at which sequential Gaussian activations merge into a single peak that may be misidentified as a propagating front^25^ (Extended Data Fig. 7d). Wave detection remained robust across variations in propagation velocity, wavefront width, spatial gap width and noise levels (Extended Data Fig. 7e–g). Receiver operating characteristic (ROC) analysis across 8,462 simulations yielded an AUC of 0.999 (Extended Data Fig. 7j). The sensitivity and specificity curves intersected at an event-level classification threshold of approximately 0.41, with corresponding sensitivity and specificity of 98.7% and 98.5%, respectively (Extended Data Fig. 7h). Using this threshold, we further estimated the range of detectable propagation velocities as a function of imaging sampling rate (Extended Data Fig. 7i). Together, these results demonstrate the reliability of TWS in detecting travelling waves across a broad range of spatiotemporal parameters and imaging conditions.

### Generalisation across conditions and systems

The scarcity of travelling waves detected by the *TWS* metric in spontaneous cortical activity (Fig. 2), despite its reliable performance on synthetic datasets (Fig. 3), prompted us to examine whether our findings generalise across experimental settings, recording modalities and biological systems. We first tested whether the low *TWS* values could be attributed to limited temporal sampling or calcium indicator kinetics. We therefore analysed one independent dataset recorded at 60 Hz (Fig. 4a)^45^ and another recorded at 35 Hz using a faster calcium indicator jGCaMP8m^2^ (Fig. 4b). These sampling rates extended the upper limit of detectable propagation velocities to 41.1 and 24.0 mm/s, respectively (Extended Data Fig. 7i). In accordance with our recordings, spontaneous activity in both datasets exhibited predominantly low *WF* × *TC* values (Fig. 4a,b, panel III; Supplementary video 14 and 15), with little evidence of coherent propagation in the wave direction maps (Fig. 4a,b, panel IV). *TWS* remained low in the 60 Hz dataset (mean *TWS* = 0.051; Fig. 4a, panel V) and in the jGCaMP8m dataset (mean *TWS* = 0.016; Fig. 4b, panel V). To estimate the expected *TWS* and its uncertainty, we applied Bayesian regression (intercept-only model) to both datasets, yielding low posterior means (60 Hz: posterior mean=0.075, 95% CrI: 0.058–0.096; jGCaMP8m: posterior mean=0.017, 95% CrI: 0.016–0.017; Extended Data Fig. 3b,c). *TWS* estimates remained low after accounting for variability in event properties (60 Hz: posterior mean=0.054, 95% CrI: 0.023–0.099; jGCaMP8m: posterior mean=0.017, 95% CrI: 0.016–0.017; event-property model, Extended Data Fig. 3b,c). Thus, the scarcity of travelling waves was reproduced in wide-field recordings from other laboratories, at higher sampling rates and with different calcium indicators.

We next examined whether the localized excitability motifs identified in our spontaneous cortical activity recordings were consistent across external datasets. Applying NMF to the 60 Hz and the jGCaMP8m datasets revealed that a similar number of components was sufficient to explain at least 90% of the signal energy (K = 9 and 6 for the 35 and 60 Hz recordings, compared to K=7 in our dataset; Extended Data Fig. 8b,d,f). To compare the spatial organization of spatial motifs across datasets, NMF was refitted independently to each dataset using seven components (Extended Data Fig. 8a,c,e). These localized components were strikingly similar between datasets (mean matched Pearson r=0.84 and 0.73 for the 12.5–60 Hz and 12.5–35 Hz comparisons, respectively; Extended Data Fig. 8g–h), suggesting a conserved organization of spatial segregation in cortical excitability.

Previous studies have reported travelling waves in response to sensory stimuli^4,8,29^. We therefore examined whether travelling waves could be identified in sensory-evoked calcium transients. We unilaterally stimulated whiskers in ten awake mice and imaged calcium activity in the contralateral cortex (Fig. 4c). Whisker stimulation reliably elicited localized cortical activation (Fig. 4c panel I, Supplementary video 16). However, similarly to spontaneous activity recordings, *TWS* values were low (Fig. 4c panel V), as further supported by the intercept-only model (posterior mean=0.067, 95% CrI: 0.050–0.091; Extended Data Fig. 3d). *TWS* estimates remained low after accounting for variability in event properties (posterior mean=0.068, 95% CrI: 0.027–0.135; event-property model, Extended Data Fig. 3d).

We then set out to test whether travelling waves can be detected in the mouse cortex under pathological conditions associated with wave activity. Specifically, cortical spreading depression is a condition that follows ischemia and is characterised by slowly advancing fronts of depolarisation that traverse grey matter irrespective of morphological boundaries^46^. Its calcium signature^46,47^ makes it a suitable positive control for evaluating the *TWS* metric. We applied our algorithm to wide-field recordings following experimental middle cerebral artery occlusion (Fig. 4d; Supplementary video 17; Methods). We observed a slowly propagating front (Fig. 4d panel I), with high *TWS* (0.73 and 0.69 across two recordings; Fig. 4d panel V). These values were markedly higher than those observed during spontaneous and sensory-evoked activity, confirming the ability of *TWS* to detect travelling waves in cortical calcium recordings.

Travelling waves have been consistently identified across different developing networks^48–50^ and are thought to result from decreased inhibition^50,51^. In the developing retina, travelling waves were reported to propagate across large retinal territories^48,49^. To examine whether such waves are detected by our algorithm, we analysed previously published *ex vivo* calcium-imaging recordings of spontaneous activity^48^ (Fig. 4e, Supplementary video 18). Retinal activity was characterised by strongly directed motion in the event momentum map (Fig. 4e, panel II), a *WF* × *TC* distribution skewed towards 1 (Fig. 4e, panel III) and a spatially contiguous wave direction map revealing coherent propagation (Fig. 4e, panel IV). These characteristics were reflected in a high *TWS* of 0.96. Furthermore, the temporal derivative profile along the direction of propagation exhibited a local minimum followed by a local maximum (Extended Data Fig. 2d), a characteristic signature of travelling waves (Extended Data Fig. 2a, Fig. 1f) that was absent in the cortical activity (Extended Data Fig. 2c). Consistently, *TWS* values were high across all six retinal recordings (mean *TWS* = 0.81; Fig. 4e panel V; see also Extended Data Fig. 12; Supplementary video 19), demonstrating that our algorithm faithfully identifies retinal travelling waves.

Travelling waves have been widely reported in voltage imaging datasets^7,8,52^. As voltage and calcium imaging capture different aspects of neuronal excitability, comparing these modalities may provide insight into the mechanisms underlying cortical spatiotemporal dynamics. Specifically, while calcium signal intensities mostly reflect neuronal spiking, voltage imaging intensities receive a large contribution from sub-threshold fluctuations^30,31^. We therefore applied our framework to a publicly available voltage imaging dataset acquired at 150 Hz in awake (n=3) and anaesthetised (n=5) mice^3^. In contrast to calcium recordings, we detected events with higher temporal coherence and intermediate *TWS* values (Fig. 4f, Supplementary video 20; *TWS*=0.36). *TWS* estimates were higher in awake voltage imaging (posterior mean=0.136, 95% CrI: 0.131–0.141; intercept-only model, Extended Data Fig. 3e) than in our spontaneous cortical calcium recordings. To quantify this difference while accounting for between-animal variability, we applied Bayesian beta regression (condition-comparison model; Methods), which supported this finding (posterior probability > 0.99).

*TWS* values further increased under anaesthesia, with events frequently exhibiting coherent wavefront propagation (Fig. 4g, Supplementary video 21; *TWS* = 0.71). The estimated *TWS* under anaesthesia was substantially higher (posterior mean=0.319, 95% CrI: 0.313–0.325; intercept-only model, Extended Data Fig. 3f) than during wakefulness, further supported by the condition-comparison model (posterior probability > 0.99). This finding is consistent with the greater prevalence of large-scale travelling waves under anaesthesia than during wakefulness reported in the original study analysing these datasets^3^. Importantly, the higher *TWS* values for voltage imaging compared to calcium imaging suggest that voltage signals may capture travelling wave components that are absent in calcium activity.

## Discussion

Here, we introduce a new framework grounded in first principles^39,40^ for quantifying travelling waves and differentiating them from sequences of localized activations (Fig. 1). We validate this approach using synthetic patterns (Fig. 3), and use it to show that travelling waves are not a prominent feature of mesoscale cortical activity measured with wide-field calcium imaging in awake mice (Fig. 2). This result was consistent across independent datasets spanning sampling rates and calcium indicators (Fig. 2l, Fig. 4a–b, Extended Data Fig. 3), as well as during localized sensory-evoked responses (Fig. 4c). In contrast, our approach robustly identifies travelling waves during cortical spreading depression (Fig. 4d), under anaesthesia in voltage imaging recordings (Fig. 4g), and during early retinal development (Fig. 4e, Extended Data Fig. 12). Together, these findings challenge the ubiquity of travelling waves in spontaneous or sensory-evoked cortical calcium activity^2,4,37,38^ and call for a revision in the approaches for quantifying travelling waves.

Interpreting propagating patterns requires accounting for how methodological choices shape inferred dynamics. We show that the Horn–Schunck optical flow method^41^, commonly used for travelling wave identification^34^, can generate flow vectors in inactive regions due to its global smoothness constraint (Extended Data Fig. 1a–b). Moreover, the smoothness parameter α influences both the spatial coherence and magnitude of the estimated flow (Extended Data Fig. 6a). This parametric choice masks regional boundaries, increases flow field homogeneity^3,14^, and results in increased plane-wave detection (Extended Data Fig. 6e). Consequently, modular activations may be misclassified as travelling waves (Extended Data Fig. 6d; Extended Data Fig. 9p–t). Furthermore, optical flow estimates motion between consecutive frames providing a local temporal description of motion, but ignoring the coherence of these patterns over time. These limitations are manifested in flow-pattern classification methods that rely on the spatial structure of instantaneous flow fields, including those based on critical point analysis^3,14,34^. In addition, such analysis does not differentiate radial wave propagation from localized increases or decreases in activity (sources and sinks, Extended Data Fig. 9f–h,k–m).

Our algorithm addresses these caveats by imposing complementary spatial and temporal criteria for wave identification. Spatially, the conversion of optical flow to an intensity-weighted momentum field attenuates flow vectors in regions of low activity, effectively reducing smoothing. Additionally, wavefront detection (WF) evaluates the spatial profile of the temporal derivative within a rectangular region aligned with the direction of motion, reducing reliance on precise estimates of flow orientation. Correspondingly, our analysis is more robust to the optical flow smoothness parameter (α) relative to conventional flow-pattern classification (Extended Data Fig. 6c,d). Temporally, by evaluating the coherence of the momentum over time (*TC*), we provide a more stringent criterion for identifying continuous propagation across an event, capturing the persistence of motion over time rather than relying on pairwise successive frame analysis (Fig. 3a–d, Fig. 4d–e,g).

The scarcity of travelling waves raises questions about the organization of spontaneous cortical activity. Tangential propagation of activity along the cortical sheet may be inherently limited. Such spatial segregation offers computational advantages and is supported by both morphological and functional investigations^17–21,23,24^. Correspondingly, we revealed that a large fraction of cortical dynamics can be explained by the recurrence of a handful of spatial activation motifs encompassing distinct cortical territories (Fig. 2q). Further, we found that the same motifs are observed across independent datasets (Extended Data Fig. 8). These findings support a modular organization at the mesoscale, with spatially structured modules exhibiting a central peak of activity and a gradual decline in intensity with distance from this centre (Fig. 2q, Extended Data Fig. 8), possibly reflecting sparser neuronal recruitment towards the periphery. The resulting overlap between the activation regions of different modules may give rise to apparent propagation when modules are sequentially recruited (Fig. 1g, h). Such activation can resemble plane waves for two adjacent modules, but also more complex rotating wave patterns, when three modules are sequentially activated^2^ (Fig. 3g, Extended Data Fig. 10). Our approach offers a path towards disentangling such discrepancies.

Applying our framework to a voltage imaging dataset acquired in awake mice^3^ yielded higher *TWS* values (Fig. 4f) compared to calcium imaging (Fig. 2g,l; Fig. 4a). This difference may reflect the extent to which each measurement technique combines suprathreshold spiking with subthreshold membrane dynamics^31,53^. Wide-field calcium fluorescence is dominated by spike-driven calcium influx in somata and spatially localized dendritic arbors, and therefore largely reports suprathreshold local excitability^1,31,54^. Voltage signals are dominated by subthreshold transmembrane synaptic currents^30,31,55^ that are substantially modulated by long-range axonal projections that reflect distant suprathreshold spiking^8,56,57^. Thus, the increased *TWS* values in wide-field voltage imaging suggest that travelling waves exist in subthreshold activity and may be related to propagation along horizontal fibre networks. Further, such fast transients would be more prominent at the fast acquisition rate in the voltage imaging dataset. This may explain a wide body of literature reporting waves in voltage recordings^9,15,37^. Applying our method to simultaneously-acquired calcium and voltage imaging datasets could provide a more holistic view of the discrepancy between modular and propagating patterns.

Our work provides a stepping stone for future investigations into the organization of cortical activity and the conditions under which travelling waves emerge. First, our analysis is focused on bouts of high-intensity activations (Methods, Extended Data Fig. 7b) and does not exclude the possibility of low-amplitude travelling waves superimposed on large modular activations. Subtracting the dominant modular structure from the data and investigating the residual signals may reveal a higher diversity of activation patterns. While our results hold for high sampling rate (60 Hz) and fast calcium sensors (GCaMP6f and jGCaMP8m; Fig. 4a and 4b), our conclusions remain constrained by the spatial and temporal resolution of the imaging approach. GCaMP-based sensors integrate neural activity over tens to hundreds of milliseconds, potentially obscuring high temporal resolution patterns^54^, such as the propagation along axon collaterals^8^. Beyond temporal sampling, indicator kinetics may influence the segmentation and duration of detected events (Fig. 2d). Correspondingly, recordings acquired using the faster calcium indicator jGCaMP8m^2^ exhibited substantially shorter event durations (Extended Data Fig. 5k) than using GCaMP6s/f recordings (Fig. 2n, Extended Data Fig. 5l), possibly facilitated by temporal fragmentation of activation sequences into subsets. If limitations in the Calcium sensor kinetics impede the detection of travelling waves, we should expect increased *TWS* values for jGCaMP8m relative to GCaMP6s. In contrast, *TWS* decreased (Fig. 4b), suggesting that slower calcium kinetics do not underestimate travelling wave detection.

A central question is which patterns of cortical excitability predominate at different spatial granularities. At any given scale, one can ask whether activity spreads continuously across the cortical sheet or jumps between discrete functional modules. At the level of single neurons, propagation is necessarily discrete. Sampled more coarsely, however, a neural network can support propagating fronts, as we observed in the developing retina (Fig. 4e, Extended Data Fig. 12). Our cortical recordings focus on the mesoscale, where each pixel integrates the activity of hundreds of neurons, a trade-off that allows us to monitor a large fraction of the cortex simultaneously. The scarcity of travelling waves at this scale (Fig. 2, Fig. 4a-c) is unlikely to reflect a limitation of our approach. The same analysis, applied at the same scale, readily detected propagating waves during spreading depression (Fig. 4d) and under anaesthesia (Fig. 4g). Instead, it points to a distinct organization of spontaneous and evoked mesoscale activity, dominated by sequential activation of spatially stationary modules (Fig. 2, Fig. 4a-c) and consistent with distinct underlying spiking dynamics (Fig. 1c vs i). Our results do not exclude travelling waves at finer spatial scales or in other systems^9,11,58^. They do, however, call for a re-evaluation of the prevalence of waves across scales and conditions, and for their careful differentiation from sequential modular activation. The wave-quantification framework introduced here provides a principled means to this end.

## Methods

### Experimental datasets

We analysed mesoscale neural activity across multiple experimental conditions and recording modalities, combining newly acquired recordings with previously published datasets (Table 1). Newly acquired wide-field calcium-imaging recordings included spontaneous cortical activity in awake mice (n=10), whisker-evoked responses (n=10), and cortical spreading depression (n=2). To assess the generalizability of our findings, we additionally analysed two independent wide-field cortical calcium-imaging datasets^2,45^ (n=4 mice each), ex vivo calcium-imaging recordings from embryonic mouse retinas^48^, and cortical voltage-imaging recordings from awake (n=3) and anaesthetised (n=5) mice^3^. Dataset-specific acquisition parameters, indicators, sampling rates and preprocessing procedures are detailed below.

| Dataset | Source | Animals | Imaging modality / indicator | Analysis rate |
|---|---|---|---|---|
| Spontaneous cortex, Fig. 2 | Newly acquired | 10 | Wide-field calcium, Thy1-GCaMP6s | 12.5 Hz |
| Spontaneous cortex, Fig. 4a | Public dataset<sup>45</sup> | 4 | Wide-field calcium, GCaMP6f and GCaMP6s | 60 Hz |
| Spontaneous cortex, Fig. 4b | Public dataset<sup>2</sup> | 4 | Wide-field calcium, jGCaMP8m | 35 Hz |
| Whisker-evoked cortex, Fig. 4c | Newly acquired | 10 | Wide-field calcium, Thy1-GCaMP6s | 25 Hz |
| Cortical spreading depression, Fig. 4d | Newly acquired | 2 | Wide-field calcium, Cdh5-GCaMP8m and Thy1-GCaMP8m | 6.25 Hz |
| Developing retina, Fig. 4e | Public dataset<sup>48</sup> | Not specified | Ex vivo calcium, Cal-520 or GCaMP6s | 10 Hz |
| Awake voltage imaging, Fig. 4f | Public dataset<sup>3</sup> | 3 | GEVI chiVSFP Butterfly | 150 Hz |
| Anaesthetised voltage imaging, Fig. 4g | Public dataset<sup>3</sup> | 5 | GEVI chiVSFP Butterfly | 150 Hz |

### Animals

All procedures involving mice were conducted under the approval and strict control of the Tel Aviv University Ethics Committee for Animal Experiments (approval number 04-20-060). A total of 22 mice were used in the experiments conducted for this study. Twenty Thy1-GCaMP6s mice (ten males and ten females) were used for the recordings: ten mice for spontaneous cortical activity and ten mice for whisker-evoked recordings. Two additional transgenic mice, one male Cdh5-GCaMP8m mouse and one female Thy1-GCaMP8m mouse, were used for cortical spreading depression experiments. Mice were maintained under a reversed light-dark cycle, allowing experiments to be performed during their active phase. Individual animal characteristics and experimental conditions are summarized below.

| **Mouse ID** | **Sex** | **Age (days)** | **Experimental Condition** | **Transgenic Line** |
|---|---|---|---|---|
| 54MRL | M | 128 | Spontaneous activity | Thy1-GCaMP6s |
| 63MR | M | 119 | Spontaneous activity | Thy1-GCaMP6s |
| 187FN | F | 189 | Spontaneous activity | Thy1-GCaMP6s |
| 203MN | M | 169 | Spontaneous activity | Thy1-GCaMP6s |
| 204FR | F | 148 | Spontaneous activity | Thy1-GCaMP6s |
| 206FRL | F | 148 | Spontaneous activity | Thy1-GCaMP6s |
| 211MRR | M | 148 | Spontaneous activity | Thy1-GCaMP6s |
| 218MN | M | 70 | Spontaneous activity | Thy1-GCaMP6s |
| 21ML | M | 239 | Spontaneous activity | Thy1-GCaMP6s |
| 221ML | M | 172 | Spontaneous activity | Thy1-GCaMP6s |
| 232FN | F | 157 | Whisker stimulation | Thy1-GCaMP6s |
| 241FRLL | F | 150 | Whisker stimulation | Thy1-GCaMP6s |
| 252MR | M | 166 | Whisker stimulation | Thy1-GCaMP6s |
| 226MR | M | 157 | Whisker stimulation | Thy1-GCaMP6s |
| 257FR | F | 165 | Whisker stimulation | Thy1-GCaMP6s |
| 258FL | F | 200 | Whisker stimulation | Thy1-GCaMP6s |
| 259FRL | F | 200 | Whisker stimulation | Thy1-GCaMP6s |
| 261MR | M | 200 | Whisker stimulation | Thy1-GCaMP6s |
| 260FN | F | 200 | Whisker stimulation | Thy1-GCaMP6s |
| 256FLL | F | 166 | Whisker stimulation | Thy1-GCaMP6s |
| 31MR | M | 67 | Cortical spreading depression | Cdh5-GCaMP8m |
| 42RL | F | 171 | Cortical spreading depression | Thy1-GCaMP8m |

### Surgery

Mice were implanted with a chronic, minimally invasive intact-skull cranial window following Silasi *et al*.^59^. Briefly, clear-drying dental cement (C&B Metabond, Parkell) was applied over the intact skull, making it partially transparent, and lowering the invasiveness of the procedure compared to other craniotomies. The window was then covered by a glass coverslip (9 × 8 mm) and a headpost frame was glued around the window. Following surgery, mice underwent a one-week recovery period with pain management and daily monitoring in their home cages before further experimental procedures.

### Habituation and head fixation

Following recovery from surgery, mice underwent a two-week habituation and recording period. During the first week, mice were subjected to mild water restriction, accompanied by daily 15-min habituation sessions to the imaging apparatus. On the fifth day, whisker-evoked cortical responses were recorded from the whisker-stimulation group using wide-field calcium imaging, with stimulation controlled by a custom Arduino program. On the first day of the second week, spontaneous cortical activity was recorded for 40 min in each mouse of the spontaneous-activity group.

### Wide-field imaging system and measurement

Wide-field calcium imaging was performed in transgenic mice expressing the genetically encoded calcium indicator GCaMP6s under the Thy1 promoter (Thy1-GCaMP6s line 4.3, Jackson Laboratory, JAX 024275). Excitation was provided by two LEDs, 470 nm (blue, M470L5 from Thorlabs) and 405 nm (violet, M405LP1 from Thorlabs). The latter was used to estimate fluorescence fluctuations unrelated to calcium binding, including changes in tissue reflectance and scattering^60,61^. The two excitation wavelengths were delivered sequentially using frame-by-frame strobing, with equal exposure durations for both wavelengths. Strobing and camera exposure were synchronized by the camera to ensure temporal alignment between the two channels. After separation of the interleaved channels, the effective sampling rate of the calcium activity signal was 12.5 Hz for the spontaneous activity and 25 Hz for the whisker-evoked activity. To quantify fluctuations in neuronal activity, we calculated the relative fluorescence change (ΔF/F) with respect to baseline fluorescence^62^:

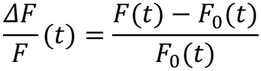

where *F*(*t*) represents the measured fluorescence intensity at time *t*, and *F*_0_(*t*) is the baseline fluorescence estimated as:

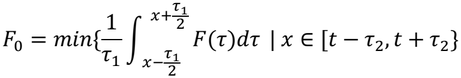

where *τ*_1_ denotes the duration of the moving-average window, and *τ*_2_ defines the temporal range over which the minimum moving average was determined.

### Hemodynamic correction

Fluctuations in calcium intensity signals can occur due to factors unrelated to internal calcium concentration, such as hemodynamic processes that alter tissue reflectance and absorbance. To address this, a correction was applied to the calcium signal by utilizing the isosbestic absorption wavelength of GCaMP6. Specifically, we alternated the excitation light between 470 nm (blue, functional) and 405 nm (violet, isosbestic) in consecutive frames. This approach allows us to separate the calcium signal from confounding factors.

To correct for haemodynamic contributions, pixel-wise linear regression was performed using the violet-channel signal to estimate calcium-independent fluctuations in the blue-channel signal^60^:

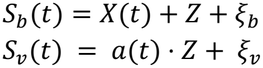

where *S*_*b*_ and *S*_*v*_ are the 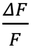 signals captured in the blue and violet channels respectively, *ξ*_*b*_ and *ξ*_*v*_ are additive white Gaussian noise, *X* is the calcium dependent signal, *Z* is the calcium independent signal and *a* is the coefficient representing the intrinsic processes.

### Normalization and resizing

To ensure comparability across datasets with varying intensity scales, normalization was performed over extended recordings. The 99.9th percentile of the absolute signal values across all pixels within the cortical mask and all time points was used as the normalization factor. Pixels were divided by this factor, and clipped to the range [0,1]. This procedure reduced the influence of outliers while preserving the dynamic range of biologically meaningful signals. Spatial downsampling was performed by resizing each frame individually to 128 × 128 pixels for bilateral cortical recordings or 128 × 64 pixels for recordings restricted to a single hemisphere (e.g. whisker-evoked activity), using OpenCV’s cv2.resize function with INTER_AREA interpolation.

### Atlas alignment

Wide-field imaging data were aligned to a reference atlas using a semi-automated procedure. An average fluorescence image across all frames and conditions was computed, and then the corresponding landmarks on the experimental image and atlas were manually selected. These landmarks were used to estimate an affine transformation, which was applied to every imaging frame using cubic interpolation. Regions outside the cortical imaging area were excluded using a binary mask. Transform parameters and landmarks were saved, and the final alignment was verified by visual inspection.

### Optical flow and *momentum* field

To estimate pixel-wise motion across the imaging sequence, we applied the classical Horn–Schunck method^41^. The algorithm estimates optical flow by enforcing brightness constancy and global smoothness. The flow’s smoothness constraint is controlled by a tunable parameter α, and the flow field is computed iteratively. Convergence was assessed via the relative update error of flow vectors across iterations. Across all mice and frames (N=199,738), the mean number of iterations to reach a relative error below 0.5% was 99, and 95% of frames achieved this by 125 iterations (Extended Data Fig. 6b). Thus, 150 iterations were used for all analyses. The smoothness parameter α was set to 0.3. *TWS* remained low across a broad range of α values (Extended Data Fig. 6c–d), with larger α producing modestly higher values. Visual inspection of *momentum* fields showed that low α yields noisy, under-smoothed estimates, whereas high α can oversmooth and attenuate velocities^14^ (Extended Data Fig. 6a). *α* = 0.3 was chosen, balancing noise suppression and signal preservation, comparable with previous studies using *α* ≤ 0.5^3,14,34^.

To incorporate local activity levels into the motion analysis, we constructed an intensity-weighted flow field 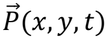 by multiplying the optical flow vectors with the corresponding intensities *I*(*x, y, t*) pixel-wise (Hadamard product):

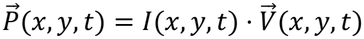

This formulation preserves local flow directions while weighting vector magnitudes by activity intensity, thereby attenuating flow vectors assigned to low-intensity regions by the global smoothness constraint.

### Wavefront detection – *WF*

Wavefront detection (*WF*) was designed to identify a propagating wavefront by quantifying the spatial profile of the temporal derivative (Extended Data Fig. 2). Specifically, a propagating wavefront was defined by a negative local minimum followed by a positive local maximum along the direction of motion (Extended Data Fig. 2 panel IV). For each event, pixels (i,j) were assigned a value of 1 if the characteristic wavefront signature (Fig. 1f) was detected in at least one frame during the event, and 0 otherwise (*WF*(i,j) ∈ {0,1}).

To detect wavefronts, we calculated the temporal intensity derivative from consecutive frames (Extended Data Fig. 2 panels I–II). For each pixel and frame, a rectangular sampling region of 34 × 4 pixels (approximately 2.3 × 0.27 mm in cortical recordings) was centred on the pixel and aligned with the local optical flow direction (Extended Data Fig. 2 panel III). The spatial profile of the temporal derivative was then extracted along this region using Bresenham’s line algorithm^63^ (Extended Data Fig. 2 panel IV). We smoothed the resulting one-dimensional profile using a Gaussian filter (standard deviation of 1 pixel) to reduce high-frequency noise. We then identified local extrema along the sampled direction using SciPy’s `find_peaks` function. A wavefront was detected when the profile contained exactly one negative local minimum followed by exactly one positive local maximum. The lower and upper thresholds were defined as the mean temporal derivative minus and plus one standard deviation, respectively, calculated across the analysed event (Extended Data Fig. 2 panel IV, black dotted lines). The minimum was required to fall below the lower threshold and the maximum to exceed the upper threshold. This procedure was applied to all pixels within the brain mask and all frames of the analysed event. At the edges, where the rectangular sampling region extends beyond the imaging field, coordinates were clipped to the image boundaries. Zero-valued temporal derivative values were excluded before evaluating the one-dimensional profile.

### Temporal coherence – *TC*

Temporal coherence (*TC*) was computed at each pixel (*i, j*) from the *momentum* field 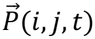 of every activity event. For a given pixel, *TC* quantifies the consistency of the local flow direction across the duration of the activity event (ΔT), yielding a single scalar value per pixel:

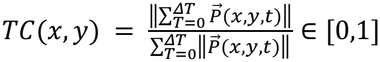

The numerator was defined as the Euclidean norm of the summed *momentum* vectors across time (T) during the event, and the denominator as the sum over the Euclidean norms of the *momentum* vectors. The normalization by the summed *momentum* magnitudes over the event (denominator) yields *TC* values between 0 and 1. High *TC* values indicate that flow vectors remain aligned in direction across time, whereas low values arise when directional changes cause cancellation in the cumulative vector sum.

### Variance threshold σ

To restrict the analysis to dynamically active regions, we applied a variance-based threshold to the fluorescence signals. For each pixel, temporal variance was calculated across the analysed activity events. As fluorescence signals were normalized to [0, 1], the maximum theoretical variance was 0.25. We therefore defined a dimensionless threshold parameter σ, specifying the minimum variance as a fraction of this maximum. Pixels whose temporal variance exceeded σ × 0.25 were defined as *active pixels* and included in the analysis. Lower σ values resulted in broader spatial inclusion, whereas higher values restricted the analysis to pixels exhibiting greater temporal variability. Increasing σ consequently increased the proportion of events with smaller analysed areas (Extended Data Fig. 7b). Based on this relationship, we selected σ = 0.035 (absolute variance threshold=0.00875), for the main analysis.

### Travelling wave score - TWS

The *TWS* metric quantifies the fraction of active cortical pixels exhibiting coherent travelling wave dynamics. Pixels exceeding the variance threshold were considered active. For each active pixel, wavefront detection and temporal coherence metrics were computed (Methods – Wavefront detection, Temporal Coherence). The *TWS* was defined as the proportion of active pixels that exhibited both a detectable wavefront and temporal coherence, satisfying the criterion *WF*(*i, j*) ⋅ *TC*(*i, j*) > 0.5:

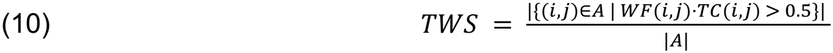

where *A* = {(*i, j*) ∈ *Ω*| *Var*_t_[*I*(*i, j, t*)] > 0.25 ⋅ *σ*} is the set of active pixels and *Ω* is the cortical mask.

At each pixel, *WF*(*i, j*) ∈ {0,1} indicates wavefront presence, and *TC*(*i, j*) ∈ [0,1] quantifies temporal coherence across the event. Distributions of *WF* × *TC* values were computed across active pixels, including those with no detected wavefront (WF = 0). The *WF* × *TC* threshold of 0.5 identifies pixels exhibiting both a detected wavefront and a temporally consistent propagation direction across the event. Higher *TWS* values therefore indicate a greater spatial prevalence of coherent wavefront propagation. *TWS* remained consistently low across a range of *WF* × *TC* thresholds in spontaneous cortical activity (Extended Data Fig. 7a).

### Wave direction map

To visualize the spatial distribution and directionality of travelling waves, we constructed a *wave direction map* defined over the cortical surface. The *momentum* vector field was summed across all frames of the analysed event to create the *event momentum map*. To extract local directional trends and facilitate visualisation, the resulting vectors were averaged within a 3 × 3 pixel neighbourhood centred on each pixel. Active pixels with *WF* × *TC* > 0.5 were coloured using a circular hue colourmap, with hue encoding the direction of the locally averaged event-integrated *momentum* vectors and saturation encoding the *WF* × *TC* value. The remaining active pixels were displayed in grey.

### Event detection

To generalize and evaluate the robustness of our findings, the analysis was extended to longer recordings and additional datasets. For each recording, intensity was averaged across pixels within the cortical mask at each time point, yielding a global activity trace. To identify activity events, the peaks and the troughs of the trace were identified using SciPy’s find_peaks function with a prominence of 0.1. Peaks were defined as local maxima exceeding the 66th percentile of the signal and troughs as local minima falling below the 33rd percentile. For each valid peak, the nearest troughs on either side were identified by searching for the deepest point before and after the peak, terminating the search when the signal began to increase. These two troughs defined the temporal boundaries of the activity event (Fig. 2d). Each detected event was then subjected to downstream analysis using our algorithm (Fig. 2e–f).

### Noise estimation

To estimate experimental noise levels, we analysed all activity events across all recordings from the 10 mice. Residuals were obtained by subtracting Gaussian-filtered activity from the original signal using filter widths (Gaussian standard deviations) ranging from 1 to 5 pixels. For each event and filter width, the standard deviation was computed over all residual values across space and time (Extended Data Fig. 7k). Spatially and temporally independent zero-mean Gaussian noise with a standard deviation of 0.03 (corresponding to a filter width of 2 pixels) was used as a reference cortical noise level. For the broader synthetic evaluation (Extended Data Fig. 7c), zero mean Gaussian noise with standard deviations of 0.015, 0.03 and 0.045 was used.

### Feature extraction

Event duration was calculated as the time between event onset and offset, expressed in seconds (Methods – Event detection). Average intensity was computed by averaging pixel intensities within each frame and subsequently averaging across all frames to quantify overall signal magnitude. Active area was quantified as a weighted measure of cortical activation: connected components of active pixels were identified within each hemisphere. The squared sizes of these components were summed and normalized by the product of the number of active pixels and the total cortical area, yielding a value between 0 and 1 that emphasizes large, continuous activated regions over scattered activity.

### Non-negative matrix factorization of spontaneous cortical activity

To characterize recurring spatial patterns of spontaneous cortical activation, we performed non-negative matrix factorization (NMF) on event-averaged calcium activity maps from three independent datasets: our GCaMP6s recordings (12.5 Hz, n=10 mice), publicly available jGCaMP8m recordings (35 Hz, n=4 mice), and GCaMP6s/GCaMP6f recordings (60 Hz, n=4 mice). Imaging frames were represented on a 128 × 128 pixel grid and restricted to the cortical mask. Spontaneous activity events were identified as described above (Methods – Event detection). For each event, a pixel-wise baseline was calculated as the median fluorescence of the five preceding frames. Positive baseline-subtracted activity was then averaged across the event to obtain a non-negative spatial activation map.

For each dataset, the resulting event-by-pixel matrix *X* was independently decomposed as *X* ≈ *WH*, where *W* contains event-specific component weights and *H* contains spatial motifs. NMF was implemented using scikit-learn with NNDSVDa initialization, coordinate-descent optimization, a maximum of 2,000 iterations and a convergence tolerance of 10^−4^. The number of components *K* was varied from 1 to 12. Model performance was evaluated using mouse-wise cross-validation: five random train–test splits holding out 20% of mice in our dataset and leave-one-mouse-out cross-validation in both external datasets. Spatial motifs were fitted exclusively to training events, and non-negative weights were estimated for held-out events. Reconstruction performance was quantified as explained signal energy, 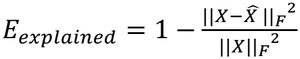, where 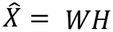. The minimum number of components (K) achieving at least 90% mean held-out explained energy was 7, 6 and 9 for the 12.5, 60 and 35 Hz datasets, respectively (Extended Data Fig. 8b,d,f). To facilitate cross-dataset comparison, NMF was refitted independently to each dataset using seven components, which were ranked in descending order of their total contribution to reconstructed activity across events and cortical pixels. To quantify cross-dataset motif similarity, we computed pairwise spatial Pearson correlations between our seven motifs and those from each external dataset within the intersection of the cortical masks. Components from each external dataset were independently matched to those from our recordings by solving the linear assignment problem, maximizing the sum of spatial correlations under a one-to-one assignment constraint^64^. Based on the resulting assignments, motifs from the external datasets were reordered to correspond to those from our recordings (Extended Data Fig. 8c,e), while retaining their original component labels. Motifs from our recordings (Extended Data Fig. 8a) and spatial correlation matrices (Extended Data Fig. 8g–h) were displayed in the original ranked order. For the representative cortical event in Extended Data Fig. 8i–j, non-negative component weights were estimated independently for each frame using the seven fixed motifs, and frame-wise explained signal energy was calculated.

### Bayesian beta regression

To characterize the distribution of *TWS* values and assess their relationship with event properties, we modelled event-level scores using Bayesian beta regression^65^. Three model formulations were used: an intercept-only model estimating the overall mean TWS, an event-property model incorporating active area, duration and average intensity as predictors, and a condition-comparison model assessing differences between experimental conditions while accounting for between-animal variability. The first two models were fitted separately to each dataset or experimental condition, whereas the third was fitted jointly to the conditions being compared. As the beta distribution is defined for values strictly between 0 and 1, *TWS* values equal to 0 or 1 were constrained to the interval [0.001, 0.999] before model fitting.

#### Intercept-only model

The intercept-only model estimated the overall, unadjusted mean *TWS* across events for each dataset (Extended Data Fig. 3a–f) and assessed the sensitivity of *TWS* to the optical-flow smoothness parameter α (Extended Data Fig. 6c). For event i, *TWS*_*i*_ was modelled as: *TWS*_*i*_~*Beta*(*μϕ*, (1 − *μ*)*ϕ*), where μ is the expected score and ϕ is the precision parameter. The expected score was related to a global intercept through a logit link: *logit*(*μ*) = *β*_0_. The priors were: *β*_0_~*N*(0,1), *ϕ*~*Half Normal*(5). Higher values of *ϕ* indicate lower dispersion of *TWS* values around the expected mean.

#### Event-property model

To assess whether *TWS* varied with event properties, the intercept-only model was extended to include active area, duration and average intensity as predictors (Extended Data Fig. 3a–f). Predictors were standardized within each dataset to zero mean and unit variance. For event i, the *TWS* was modelled as *TWS*_*i*_~*Beta*(*μϕ*, (1 − *μ*)*ϕ*). The expected event-level score μ_i_ was related to the predictors through:

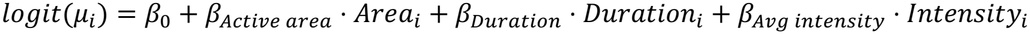

where *Area*_*i*_ is the standardized active area, *Duration* is the standardized event duration and *Intensity*_*i*_ is the standardized average intensity.

Independent weakly regularizing priors were assigned to the intercept and regression coefficients *β*_0_, *β*_*Active area*_, *β*_*Duration*_, *β*_*Avg intensity*_ ~ *N*(0,1). The precision parameter was assigned as *ϕ*~*Half Normal*(5). Each regression coefficient represents the expected change in the log-odds of the mean *TWS* associated with a one-standard-deviation increase in the corresponding predictor, conditional on the other predictors. Positive coefficients indicate that higher predictor values are associated with higher expected *TWS* values, whereas negative coefficients indicate an association with lower expected scores. To obtain a single fitted *TWS* estimate for each dataset, the event-specific posterior expected values, *μ*_*i*_, were averaged across all observed events within each posterior draw.

#### Condition-comparison model

To compare spontaneous cortical calcium activity with awake voltage imaging (Figs. 2l and 4f) and awake with anaesthetised voltage imaging (Fig. 4f, g), event-level *TWS* values were modelled jointly using hierarchical Bayesian beta regression. Condition was included as a fixed effect and animal identity as a random intercept, with separate precision parameters for each condition. The intercept, condition coefficient, between-animal standard deviation, and condition-specific precision parameters were assigned *Normal*(0,1.5), *Normal*(0,1), *Half Normal*(1), and *Half Normal*(10) priors, respectively. Condition-level expected TWS values were calculated with animal-specific random effects set to zero. Posterior differences between conditions and their corresponding probabilities were estimated from the joint posterior distribution.

Posterior distributions were estimated using the No-U-Turn Sampler implemented in PyMC. Four independent chains were run, each with 1,000 tuning iterations followed by 2,000 posterior samples. The target acceptance probability was set to 0.95. Parameter estimates are reported as posterior means and 95% credible intervals (CrI), defined by the 2.5th and 97.5th percentiles of the posterior distribution. Sampling convergence and efficiency were assessed using trace plots, rank-normalized 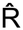 statistics, and effective sample sizes. Posterior predictive samples were generated from the fitted event-property models, and posterior predictive checks were used to assess whether the models reproduced the observed *TWS* distributions.

### Synthetic data

To evaluate the algorithm under controlled conditions, we generated synthetic spatiotemporal activity patterns representing travelling waves, stationary activations and sequential modular activations (Fig. 3). Simulations were defined over spatial dimensions N × M and T temporal frames, using Gaussian functions, parametric wave functions and a reaction–diffusion model.

Synthetic activity patterns were matched to the experimental calcium imaging data in three respects: spatial grid (128 × 64 pixels, corresponding to a single cortical hemisphere), intensity scale ([0, 1]; Methods – Normalization and resizing) and experimentally informed additive noise levels (Gaussian standard deviations of 0.015, 0.03 and 0.045, with 0.03 serving as the reference experimental noise level; Methods – Noise estimation). Other parameters, including activation width, duration, spatial separation, temporal delay, propagation velocity and wavefront width, were systematically varied to evaluate algorithm performance across a broad range of spatiotemporal activity configurations. Representative patterns are described below, while systematic parameter sweeps evaluating detection accuracy and robustness are detailed in the following section (Extended Data Fig. 7).

#### 1. Single Gaussian (static)

To simulate a localized activation without propagation, we generated a spatiotemporal Gaussian with intensity that increased and subsequently decreased at a fixed spatial location (Fig. 3e, Supplementary video 8):

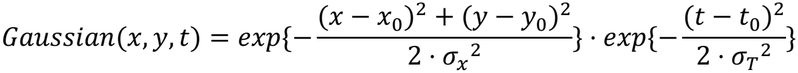

where (*x*_0_, *y*_0_, *t*_0_) denotes the spatiotemporal center, and *σ*_*x*_ and *σ*_*T*_ are the spatial and temporal standard deviations, respectively.

#### 2. Single moving Gaussian

To model an activation containing both stationary and propagating components, we generated a spatial Gaussian that initially increased in intensity at a fixed location, subsequently translated at constant velocity *v*, and finally decayed at its terminal location (Fig. 3h, Supplementary video 13):

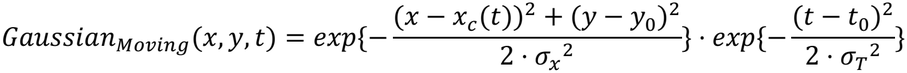

where *x*_*c*_(*t*) denotes the time-dependent spatial center, which remains stationary during the initial growth and final decay phases and moves at constant velocity *v* during propagation.

#### 3. Two sequential Gaussians

To simulate sequential modular activations, we generated two spatially stationary Gaussian sources activated at different locations and times. Spatial separation (Δx) and temporal delay (Δt) were varied relative to the Gaussian spatial and temporal widths (σ_x_ and σ_t_) to examine a broad range of activation configurations (Extended Data Fig. 7d). For the representative example shown in Fig. 3f, both separations were set to 2.5 times their corresponding standard deviations (Δx = 2.5σ_x_, Δt = 2.5σ_t_).

#### 4. Three sequential Gaussians

To examine apparent propagation with more complex spatial geometries, we extended the sequential activation model to three Gaussian sources arranged at the vertices of a triangle and activated sequentially (Fig. 3g; Extended Data Fig. 10a, b; Supplementary video 11). Simulations were generated at 35 Hz and examined following 2–8 Hz bandpass filtering to characterize the resulting Hilbert-phase and optical-flow patterns, including apparent rotating wave structures.

#### 5. Plane wave

A continuously propagating planar wavefront was generated using a translating Gaussian spatial profile (Fig. 3a, Supplementary video 4):

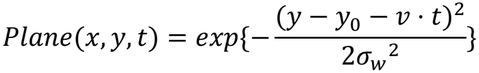

where *v* is the propagation velocity and *σ*_*w*_ is the Gaussian standard deviation determining the wavefront width

#### 6. Radial wave

A radially expanding wavefront was generated using a Gaussian-modulated circular profile (Fig. 3c, Supplementary video 6):

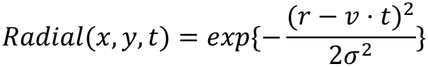

where 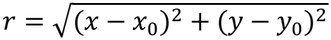 is the distance from the propagation center, *v* is the propagation velocity, and *σ* is the Gaussian standard deviation determining the wavefront width. This model simulated outward propagation from a central source.

#### 7. Radial wave with simulated signal discontinuities

To evaluate the robustness of wave detection to signal obscuration by pial vessels in wide-field calcium imaging^60^, we introduced spatial gaps into simulated radial waves by setting activity intensities to zero along strips perpendicular to the direction of propagation (Fig. 3d, Supplementary video 7). These gaps remained fixed throughout the simulation, interrupting the spatial continuity of the propagating wavefront. Gap widths were systematically varied from 1 to 8 pixels (approximately 0.07–0.56 mm) in increments of 1 pixel, and their effect on TWS was evaluated across three noise levels (Extended Data Fig. 7f).

#### 8. Spiral wave

A spiral wave was generated using a FitzHugh–Nagumo reaction–diffusion model^66^ with zero-flux (Neumann) boundary conditions (Fig. 3b, Supplementary video 5). The model was numerically integrated using an explicit Euler scheme with spatial and temporal steps of 2 and 0.15, respectively. Spiral-wave initiation was induced by applying external stimulation along two perpendicular domain boundaries with a temporal delay. The simulated sequence was sampled every 50 integration steps, converted to grayscale and cropped to the region of interest.

### Detection performance and robustness

To evaluate the performance and robustness of the *TWS* metric, we generated synthetic activity movies representing travelling plane waves, radial waves and sequential Gaussian activations. Each movie comprised 40 frames with spatial dimensions of 128 × 64 pixels (Left hemisphere). In total, 8,462 simulations were analysed, including 2,592 plane waves, 2,592 radial waves and 3,278 sequential Gaussian activations. For travelling waves, we varied propagation velocity (0.5, 1–11 pixels per frame), wavefront width (Gaussian standard deviation of 1–8 pixels), maximum intensity (0.7, 0.85 and 1) and additive Gaussian noise (standard deviation of 0.015, 0.03 and 0.045). The parameter ranges included propagation velocities and spatial scales previously reported for propagating cortical activity^3,67,68^. Each combination of parameters was simulated three times, yielding 2,592 simulations for each wave type. Sequential modular activations were simulated using two spatially separated Gaussian activity profiles with distinct activation times. Spatial widths ranged from 4 to 24 pixels, spatial separations from approximately 6 to 32 pixels, temporal delays from approximately 3 to 27 frames, and temporal standard deviations from 2 to 12 frames. Intensity and noise levels matched those used for the travelling-wave simulations. Different combinations of spatial separation (Δx), temporal delay (Δt) and Gaussian widths (σ_x_ and σ_t_) were tested, yielding Δx/σ_x_ and Δt/σ_t_ ratios of 2/3, 1, 1.5, 2 and 3. Each ratio was realised using multiple combinations of parameter values to assess algorithm performance across spatial and temporal scales. The tested range included conditions of substantial spatiotemporal overlap, under which two sequential stationary activations can appear as a single propagating peak^25^, providing a particularly challenging test of the algorithm’s ability to distinguish modular activations from travelling waves.

All simulations were analysed using the algorithm, with Horn–Schunck optical flow regularization α = 0.3, 150 iterations, variance threshold σ = 0.035 and *WF* × *TC* threshold of 0.5. Classification performance was evaluated by comparing event-level *TWS* from travelling waves (positive class) and sequential Gaussian activations (negative class). The event-level classification threshold (0.41) was determined by the intersection of the sensitivity and specificity curves with classification performance evaluated across the same set of simulations (Extended Data Fig. 7h). Discrimination performance was further evaluated using the receiver operating characteristic (ROC) curve and its area under the curve (AUC) (Extended Data Fig. 7j). The effects of propagation velocity and wavefront width were assessed using the plane and radial simulations (Extended Data Fig. 7e), with detectable velocity ranges estimated across sampling frequencies using the event-level classification threshold (Extended Data Fig. 7i). Additional analyses evaluated robustness to variations in signal intensity, noise and simulated signal discontinuities (Extended Data Fig. 7f,g).

### Flow-pattern classification

Flow patterns were classified using a framework adapted from previous work^3^, combining homogeneity-based detection of plane-wave frames with critical point analysis of local flow singularities using the Poincaré index and Jacobian matrix, as commonly employed in travelling-wave analysis^14,33,34^. Key parameters of the original implementation were matched, including Horn–Schunck optical flow with α = 0.5 and spatial smoothing with a 2D Gaussian filter (standard deviation of 232 μm). Analyses were performed on spatially downsampled data (64×64 pixels for cortical recordings, 64 × 32 for synthetic datasets restricted to a single hemisphere), chosen to approximate the spatial resolution used in the original study, and were applied to both intensity signals and phase representations obtained via the Hilbert transform.

Plane waves were identified using a homogeneity index:

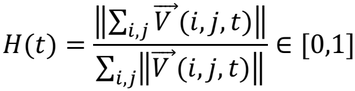

Frames exceeding the predefined homogeneity threshold (0.8; similar to previous works^2,3,14^) were classified as plane-wave frames. Frames were classified as standing waves when their spatially averaged flow magnitude fell more than two standard deviations below the temporal mean. Local singularities (sources, sinks and saddles) were detected by identifying zero-velocity points within 2×2 cells using bilinear interpolation, followed by evaluation within a 3×3 neighbourhood. The local topological structure was quantified using the Poincaré index along a circular contour, and singularity type was determined from the Jacobian matrix, estimated by finite differences, according to its determinant and trace. Candidate sources and sinks were further constrained using angular consistency criteria around the singularity. Nearby detections were merged using DBSCAN clustering (ε = 1.5 pixels, min_samples = 1), where each cluster represented its mean position and majority-assigned singularity type. Only singularities persisting for at least two consecutive frames were retained.

### Hilbert-based phase analysis

Instantaneous phase maps were obtained by applying the Hilbert transform along the temporal axis of each pixel using SciPy. The instantaneous phase was calculated as the complex argument of the resulting analytic signal:

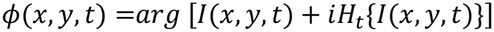

where *I* denotes the activity signal and *H*_*t*_ denotes the temporal Hilbert transform.

For the synthetic patterns shown in Fig. 3a–f,h, the temporal mean was subtracted from each pixel’s activity trace prior to phase extraction (Fig. 3, panel V). For the analysis of rotating wave patterns in synthetic data (Fig. 3g, Extended Data Fig. 10b, d), activity signals were instead bandpass filtered between 2 and 8 Hz^2^ using a zero-phase Butterworth filter (order parameter = 4). For the one-dimensional synthetic patterns (Extended Data Fig. 11a–d), phase was extracted directly from the activity signals without mean subtraction or temporal filtering. Phase latencies were determined by identifying zero-phase crossings using linear interpolation, retaining the crossing closest to the temporal origin and excluding crossings with negligible analytic signal amplitude (below 1% of the global maximum at both adjacent samples). Spatial phase gradients were computed numerically following spatial phase unwrapping and compared with the analytical derivation (Supplementary Information 1).

### Spontaneous GCaMP6s / GCaMP6f calcium imaging dataset (60 Hz)

Wide-field cortical calcium activity was analysed using a publicly available dataset^45^ acquired from awake, head-fixed transgenic mice expressing GCaMP6s and GCaMP6f indicators through chronic transparent cranial windows. Twelve-bit images were acquired with 8 × 8 on-chip spatial binning at an overall rate of 120 Hz. Alternating blue and green illumination produced calcium fluorescence and reflectance images at 60 Hz per channel, with the reflectance signal used for correction of hemodynamic artifacts. Recordings were spatially resized and normalized to the range [0,1], following the same preprocessing procedure applied to the other datasets. In total, 568 spontaneous activity events from four mice were analysed.

#### Spontaneous jGCaMP8m calcium imaging dataset (35 Hz)

Publicly available spontaneous wide-field calcium imaging recordings^2^ (35 Hz) from four awake mice (three females and one male) expressing jGCaMP8m via systemic CAP-B10 viral delivery were analysed. Recordings were haemodynamically corrected and aligned to the Allen Common Coordinate Framework, as described in the original study. Fluorescence signals were reconstructed from the first 100 singular value decomposition (SVD) components prior to temporal differentiation and divided by the mean fluorescence to obtain ΔF/F. Images were resized to 128 × 128 pixels and restricted to the provided cortical mask. To obtain non-negative signals for *momentum field* calculation, each recording was normalised by adding the absolute value of its 5th percentile, dividing by the 99.9th percentile of the shifted values and clipping to [0, 1]. In total, 4,395 spontaneous activity events from four mice were analysed.

#### Whisker stimulation dataset

Recordings targeted the left barrel cortex during mechanical stimulation of the right whisker pad using a brush in ten Thy1-GCaMP6s mice. Each recording consisted of 3,200 raw frames acquired at 50 Hz with alternating excitation wavelengths. Following haemodynamic correction (Methods), the resulting calcium recordings had an effective sampling rate of 25 Hz and were segmented into eight stimulation trials, each comprising 2 s before stimulation, 1 s during stimulation and 5 s after stimulation. Recordings were spatially resized and normalized to [0,1], following the same preprocessing procedure applied to the other datasets. Whisker-evoked responses were more spatially localised and transient than spontaneous cortical events (Fig. 4c), resulting in lower average intensity. Accordingly, the peak prominence threshold for event detection was reduced to 0.05, while all subsequent processing steps remained unchanged. In total, 80 whisker-evoked activity events from ten mice were analysed.

#### Spreading depression dataset

Adult mice underwent chronic cranial-window implantation under isoflurane anaesthesia to enable longitudinal in vivo imaging. Cranial-window implantation and middle cerebral artery (MCA) occlusion were performed as separate surgical procedures to minimize postoperative inflammation and maintain stable imaging conditions. Three weeks after implantation, baseline cortical dynamics were recorded using two-photon or wide-field microscopy. For two-photon imaging, blood plasma was labelled by intravenous injection of fluorescent dextran. Focal cerebral ischemia was then induced at the first MCA bifurcation by topical application of 20% FeCl_3_ for approximately 10 min, whereas control animals underwent sham surgery. Post-occlusion imaging was performed immediately and again 24 and 48 hours later, followed by brain collection for histological analysis. Animals were monitored daily for body weight and general welfare throughout the study.

Spreading depression recordings were acquired at 50 Hz. As inter-frame displacements were too small to be reliably resolved at this temporal resolution, recordings were temporally downsampled by a factor of eight (to 6.25 Hz) to bring inter-frame displacements within the range of reliable wave detection established through simulations (Extended Data Fig. 7e, i). Before downsampling, each pixel trace was filtered using a second-order low-pass Butterworth filter to suppress high-frequency fluctuations. Recordings were spatially resized to 128 × 128 pixels and normalized to the range [0,1].

### Retina dataset

Developing retinal activity was analysed using a publicly available ex vivo calcium imaging dataset^48^ acquired from whole-mount embryonic mouse retinas. Recordings were obtained using an epifluorescence macroscope at 10 Hz over a 4.7 × 4.7 mm field of view, with activity measured using Cal-520 or GCaMP6s and expressed as ΔF/F. Recordings were spatially resized and normalized to the range [0, 1], following the same preprocessing procedure applied to the other datasets, with the wavefront-detection rectangle corresponding to approximately 1.25 × 0.15 mm (34 × 4 pixels).

### Voltage imaging dataset

Voltage imaging activity was analysed using a publicly available dataset^3^ (n=3 awake, n=5 anaesthetised mice) with coarser spatial sampling over an approximately 5.1 × 6.0 mm field of view (44 × 52 pixels). To maintain a physical sampling scale comparable to that used for calcium imaging, the wavefront-detection rectangle was reduced to approximately 2.55 × 0.35 mm (22 × 3 pixels), and the Gaussian smoothing parameter for the extracted one-dimensional profile was reduced to σ = 0.5 pixels. The provided voltage-imaging signals contained both positive and negative values. To obtain non-negative signals for *momentum field* calculation, each recording was shifted by the absolute value of its fifth percentile and normalised to the range [0, 1], as for the other datasets. In two awake mice (M2242M and M2259F), high activity values along the cortical boundary were observed. To reduce sensitivity to these outliers, wavefront-detection thresholds were based on the median and median absolute deviation rather than the mean and standard deviation.

## Acknowledgements

This project has received funding from the Israel Science Foundation (ISF, grant No. 1597/25, MSI; ISF grant No. 2342/21, PB), and the European Research Council (ERC) under the European Union’s Horizon 2020 research and innovation program (Grant agreement No. 949838, MSI). The authors are most grateful to Alexandre Tiriac for providing retina wholemount recordings, and Timothy H. Murphy for providing wide-field calcium imaging recordings; A. Shvartsman for administrative assistance; Ariel Gilad and Boris Kunyavski for comments on the manuscript; the Shein-Idelson and the Blinder laboratories for their suggestions during this work.

## Competing interests

The authors declare no competing interests.

## Data Availability

Source data for the figures can be found at https://github.com/EvolutionaryNeuralCodingLab/NoWavesInSupraThresholdCorticalActivity. Other datasets generated during and/or analysed during the current study are available from the corresponding authors on reasonable request.

## Code Availability

The code used to analyse the data can be found at https://github.com/EvolutionaryNeuralCodingLab/NoWavesInSupraThresholdCorticalActivity.

## Contributions

A.R., M.S.I. and P.B. initiated the project and developed the wave detection algorithm. L.K. and D.K. collected the data. A.R. analysed the data and performed the statistical analysis. A.R., M.S.I. and P.B. wrote the paper. M.S.I. and P.B. acquired the funding and supervised the work.

## Extended Data Figures

**Extended Data Fig. 1.**
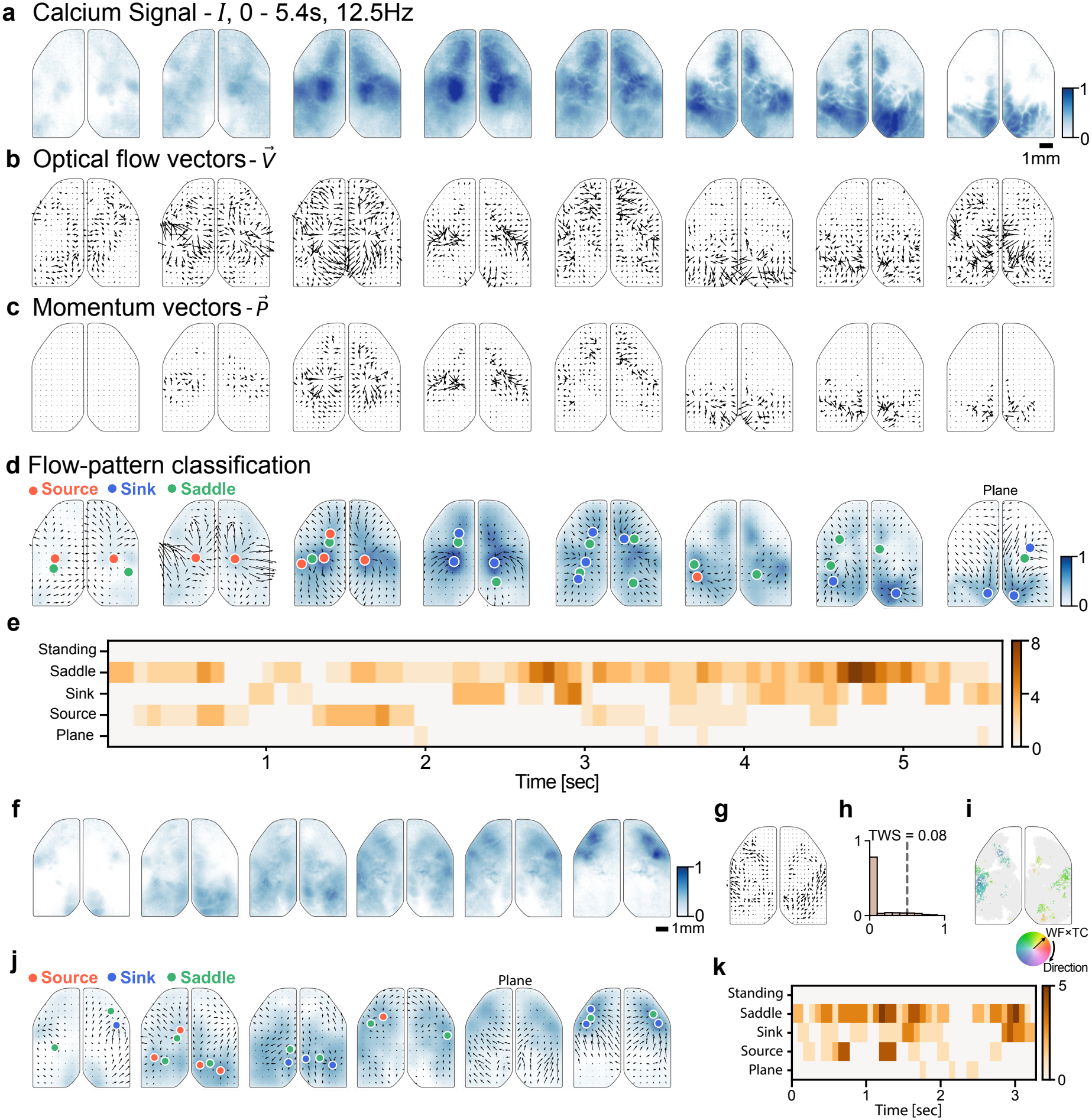
Optical-flow characterization and classification of cortical activity. **(a–e)** Representative frames from the cortical activation shown in Fig. 2b,c, illustrating **(a)** wide-field calcium imaging intensity *I*, **(b)** optical-flow velocities 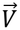, and **(c)** the resulting *momentum* field 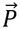. Weighting the optical-flow velocities by local calcium intensity suppresses contributions from weakly active regions and emphasises motion associated with high cortical activity. **(d)** Corresponding flow-pattern classification, identifying spatially localised sources, sinks and saddles, as well as a plane-wave pattern (Methods – Flow-pattern classification). **(e)** Temporal distribution of flow-pattern classifications throughout the event, with colour indicating the number of detected patterns in each category. **(f–k)** Example of apparent cortical propagation associated with sequential modular activations. **(f)** Wide-field calcium imaging frames from a spontaneous cortical activation exhibiting apparent propagation from the posterior visual cortex towards the anterior frontal cortex (mouse 211MRR, recording 20–23, frames 2809–2852; Supplementary Video 3). **(g)** Event momentum map suggesting net anteriorly directed propagation. **(h)** Distribution of *WF* × *TC* values, yielding a low *TWS* (0.08). **(i)** Corresponding wave direction map. **(j)** Representative frames with flow-pattern classification, revealing two spatially distinct regions of activation characterised by localised source and sink patterns, alongside a frame classified as a plane wave. **(k)** Temporal distribution of flow-pattern classifications throughout the event shown in (f). The sensitivity of *TWS* and plane-wave classification to the smoothness parameter α for this event is examined in Extended Data Fig. 6d.

**Extended Data Fig. 2.**
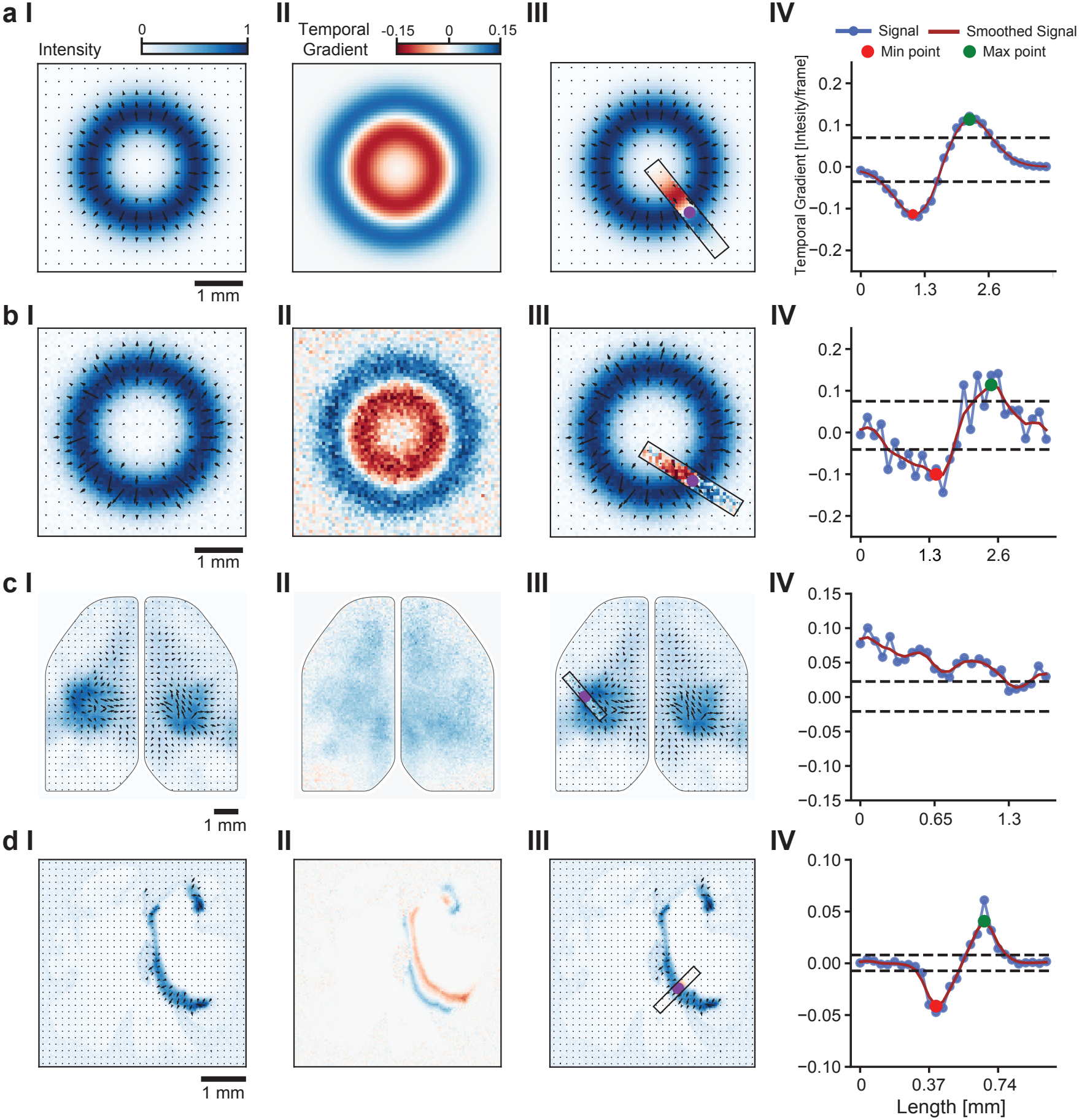
Wavefront detection. Examples of wavefront detection applied to **(a)** a simulated radial wave, **(b)** a simulated radial wave with noise levels estimated from cortical recordings (Extended Data Fig. 7k), **(c)** cortical spontaneous activity (same as in Fig. 2b), and **(d)** retinal activity (same as in Fig. 4e). **(I)** Activity frame with overlaid momentum-field vectors indicating local propagation directions. **(II)** Temporal derivative of the activity intensity. **(III)** Example of rectangular sampling region for a specific pixel, aligned to its *momentum* direction. **(IV)** One-dimensional profiles of the temporal derivative extracted along each sampling window using Bresenham’s line algorithm. The original (blue) and smoothed (red) profiles are shown. A wavefront was marked as existing when the profile contained exactly one negative local minimum below the lower threshold, followed by exactly one positive local maximum above the upper threshold. Thresholds (dashed lines) were defined as the mean temporal derivative ± one standard deviation across the analysed event. The procedure was applied at each pixel in each frame.

**Extended Data Fig. 3.**
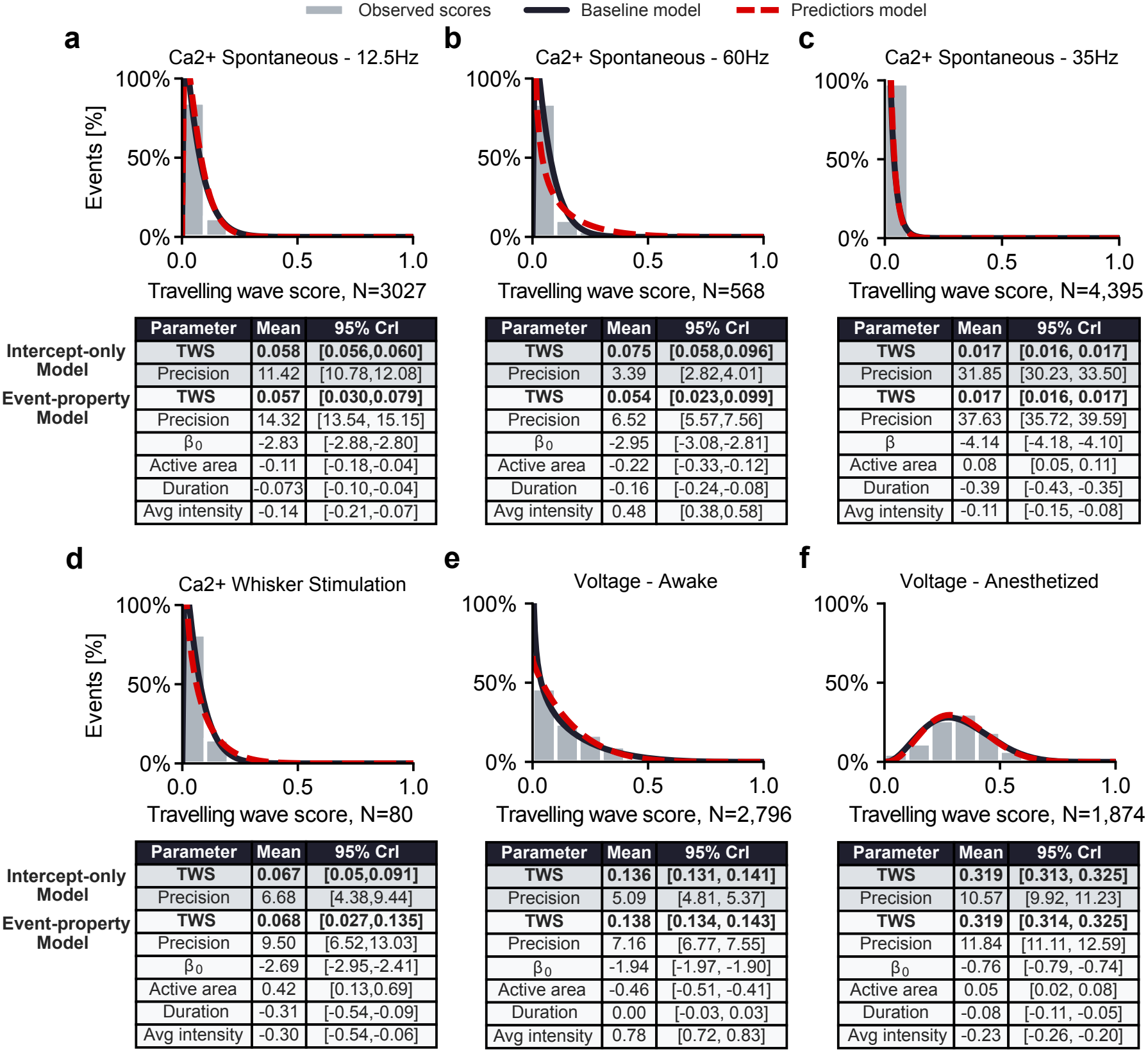
Travelling wave score distributions and Bayesian beta regression results across datasets. For each dataset, Bayesian beta regression was performed using an intercept-only model and event-property model incorporating three standardised predictors: active area, event duration, and average intensity (spatially averaged activity per frame, over the event duration). Parameter estimates for each model are reported below each panel. **(a)** Spontaneous cortical activity recorded using GCaMP6s at 12.5 Hz (n=10 mice, N=3,027 events). **(b)** Spontaneous cortical activity from an independent GCaMP6s/GCaMP6f dataset^45^ acquired at 60 Hz (n=4 mice, N=568 events). **(c)** Spontaneous cortical activity from an independent jGCaMP8m dataset^2^ acquired at 35 Hz (n=4 mice, N=4,395 events). **(d)** Whisker-evoked cortical activity recorded using GCaMP6s at 25 Hz (n=10 mice, N=80 events). **(e**,**f)** Voltage imaging activity from an independent dataset^3^, acquired at 150 Hz in fully awake (e; n=3 mice, N=2,796 events) and anaesthetised (f; n=5 mice, N=1,874 events) conditions.

**Extended Data Fig. 4.**
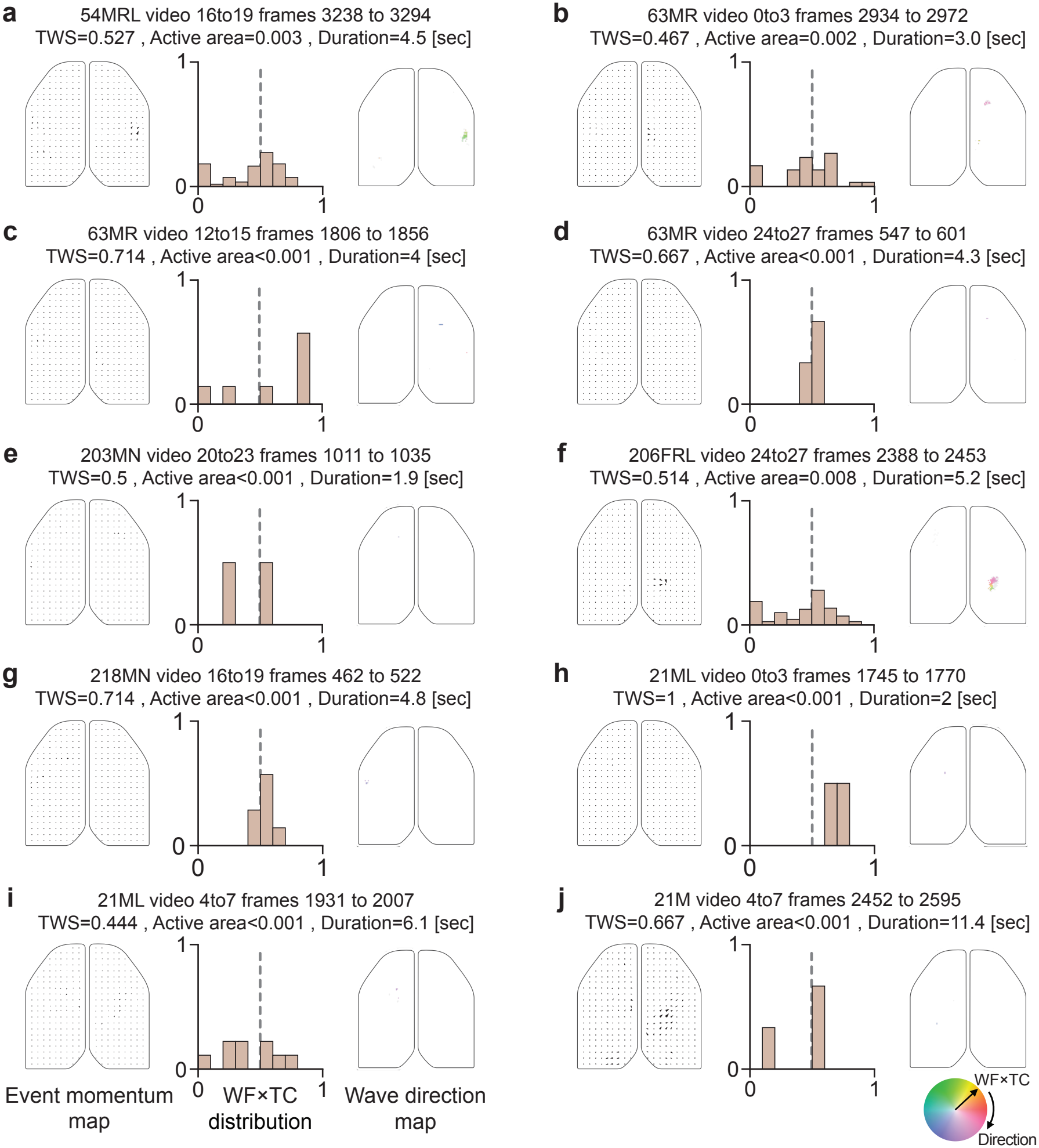
Characterization of the ten events with the highest travelling wave scores. **(a–j)** Detailed analysis of the ten cortical activity events with the highest *TWS* across the 10 mice analysed in Fig. 2. For each event, three representations are shown: the event momentum map, the distribution of pixel-wise *WF* × *TC* values, and the wave direction map showing pixels with *WF* × *TC* > 0.5 and their corresponding propagation directions. *TWS*, active area, and event duration are indicated for each event.

**Extended Data Fig. 5.**
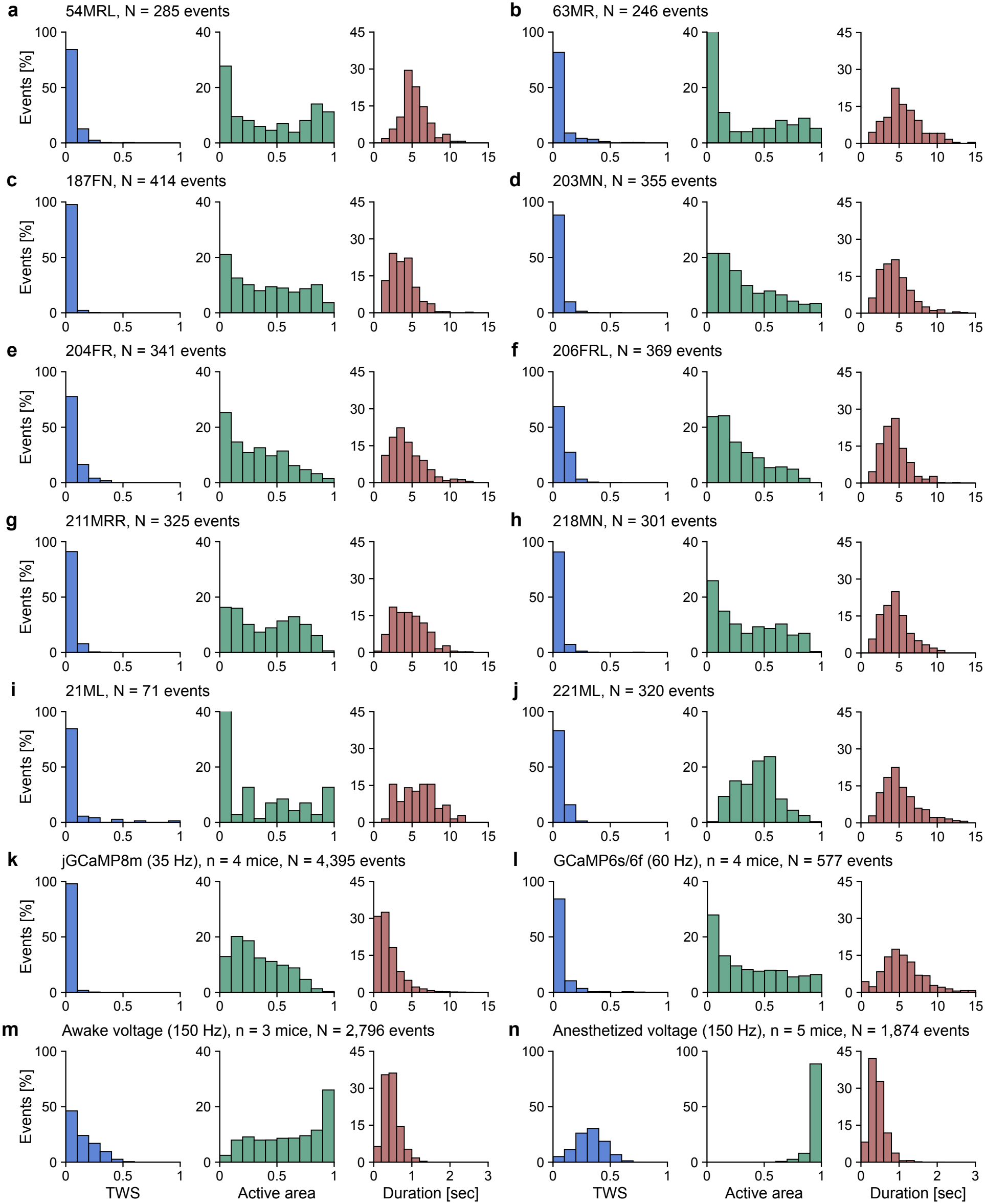
Distributions of travelling wave scores and event properties across individual mice and independent datasets. **(a–j)** Distributions of travelling wave scores (*TWS*), active area and event duration for spontaneous cortical activity recorded using wide-field GCaMP6s calcium imaging at 12.5 Hz (n=10 mice). **(k**,**l)** Corresponding distributions from independent wide-field calcium-imaging datasets using jGCaMP8m at 35 Hz^2^ (k; n=4 mice) and GCaMP6s/GCaMP6f at 60 Hz^45^ (l; n=4 mice) and **(m**,**n)** distributions from cortical voltage-imaging recordings acquired at 150 Hz^3^ in fully awake (m; n=3 mice) and anaesthetised (n; n=5 mice) conditions. Histograms show the percentage of detected events within each bin, calculated separately for each mouse (a–j) or pooled across animals within each dataset (k–n). Event counts (N) are indicated above each group. Duration bin widths were 1 s for calcium-imaging recordings and 0.2 s for voltage-imaging recordings.

**Extended Data Fig. 6.**
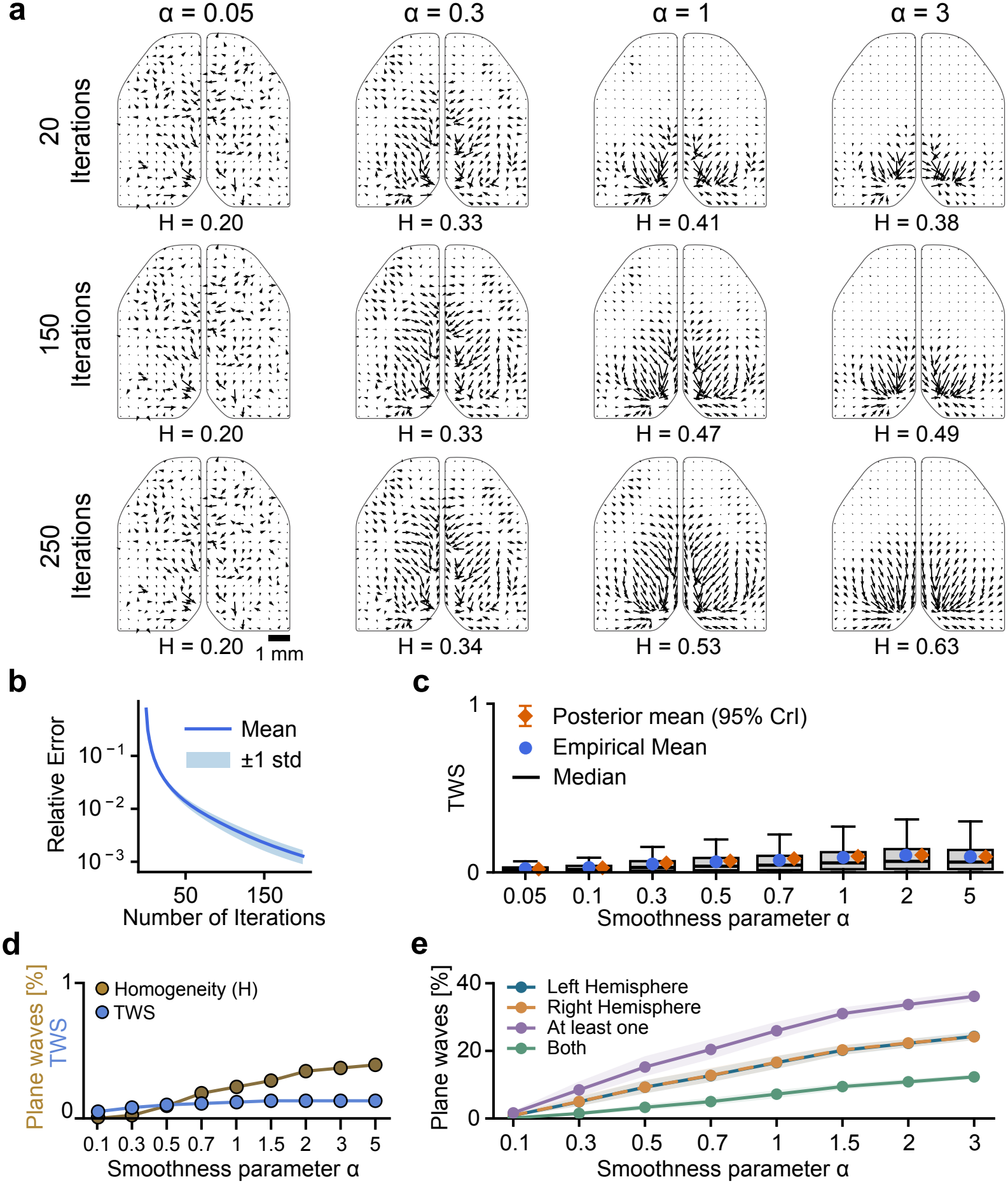
Robustness of TWS and sensitivity of flow-pattern classification to the optical-flow smoothness parameter α. **(a)** Example optical-flow fields obtained for different α values and numbers of Horn–Schunck iterations. Low α produces fragmented fields, whereas high α increases spatial smoothing and attenuates local flow structure. At α = 0.3, vector fields were qualitatively stable beyond 150 iterations. The homogeneity index (H; Methods) was calculated from the unnormalised vectors. For visualisation, vector magnitudes were normalised within each panel. **(b)** Convergence of the Horn–Schunck algorithm, quantified by the relative update error of flow vectors as a function of iteration number (logarithmic scale). Mean error (blue) and ±1 SD (shaded) were computed across all frames from all events (N=199,738). The error fell below 0.005 after approximately 100 iterations on average, with 95% of frames reaching this threshold by 125 iterations. Accordingly, 150 iterations were used in all *TWS* analyses. **(c)** Distribution of TWS across all mice (n=10) for different values of α. Boxplots indicate the interquartile range, black horizontal lines indicate medians, blue dots indicate empirical means and orange diamonds indicate posterior means with 95% credible intervals (smaller than the marker size) obtained using the intercept-only Bayesian beta regression model. *TWS* remained low across the tested range of α, with a modest absolute increase at higher values. **(d)** Effect of α on *TWS* and the fraction of frames classified as plane waves based on flow homogeneity (Methods) for the cortical activation exhibiting apparent posterior-to-anterior propagation (Extended Data Fig. 1f–k). **(e)** Percentage of frames classified as plane waves based on flow homogeneity across the ten mice analysed in Fig. 2, shown separately for each hemisphere, both hemispheres simultaneously and at least one hemisphere. Whereas plane-wave classification rates increased markedly with α, *TWS* remained low (**c**,**d**).

**Extended Data Fig. 7.**
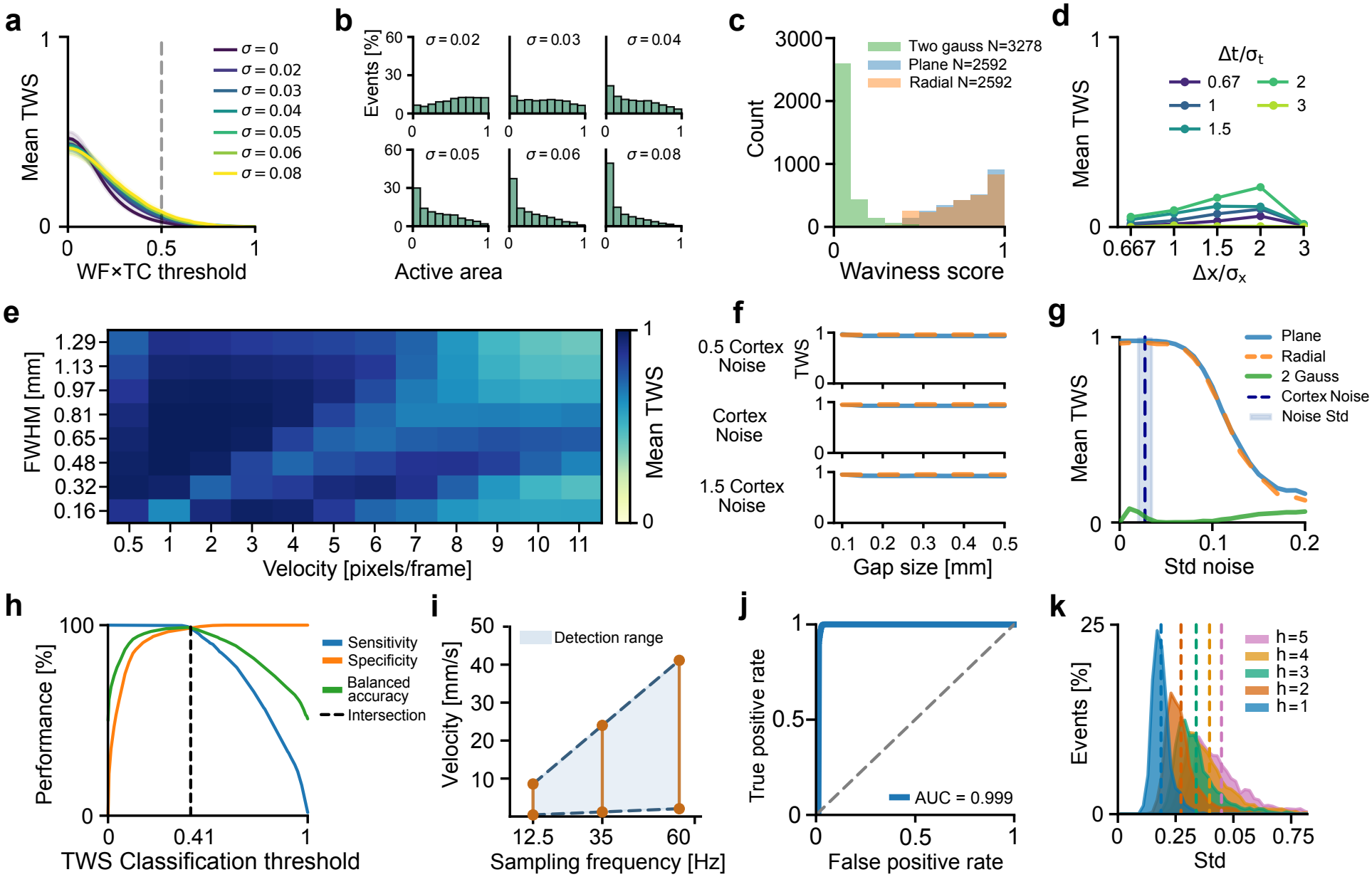
Validation and robustness of wave detection across synthetic and experimental conditions. **(a)** Mean *TWS* across spontaneous cortical events from ten mice (Fig. 2) as a function of the pixel-wise *WF* × *TC* threshold for different variance thresholds σ. The dashed line indicates the selected *WF* × *TC* threshold of 0.5. **(b)** Distributions of active area across events for different variance thresholds σ. **(c)** Distribution of *TWS* for simulated plane waves (N=2,592), radial waves (N=2,592) and sequential Gaussian activations (N=3,278). **(d)** Mean *TWS* of sequential Gaussian activations as a function of normalized spatial separation (Δx/σ_x_) and temporal delay (Δt/σ_t_), where Δx and Δt denote the spatial separation and temporal delay between activations, respectively, and σ_x_ and σ_t_ denote their spatial and temporal standard deviations of the Gaussian profiles. **(e)** Mean *TWS* of simulated travelling waves as a function of propagation velocities and wavefront widths (full width at half maximum, FWHM). **(f)** Mean *TWS* of plane and radial waves as a function of spatial gap width at three Gaussian noise levels (standard deviations of 0.015, 0.03 and 0.045, top to bottom), corresponding to 0.5×, 1× and 1.5× the estimated cortical noise level. **(g)** Mean *TWS* of simulated plane waves, radial waves and sequential Gaussian activations as a function of Gaussian noise levels. The dashed vertical line indicates the estimated cortical noise level (SD = 0.03), and the shaded region indicates its variability. **(h)** Sensitivity, specificity and balanced accuracy as functions of the event-level TWS threshold for classifying events as travelling waves. The dashed vertical line indicates the threshold (0.41) selected based on the intersection of the sensitivity and specificity curves, yielding 98.7% sensitivity and 98.5% specificity. **(i)** Range of detectable propagation velocities at sampling frequencies of 12.5, 35 and 60 Hz, derived from the velocity–wavefront width analysis in **e** using the classification threshold established in **h**. Orange markers indicate the lower and upper detectable velocity limits, and the shaded region indicates the corresponding detection range. **(j)** Receiver operating characteristic (ROC) curve for distinguishing simulated travelling waves from sequential Gaussian activations (AUC = 0.999). The dashed diagonal indicates chance-level classification. **(k)** Estimation of noise in experimental cortical events. Distributions of event-wise residual standard deviations for different Gaussian smoothing widths. Dashed lines indicate the mean for each filter width.

**Extended Data Fig. 8.**
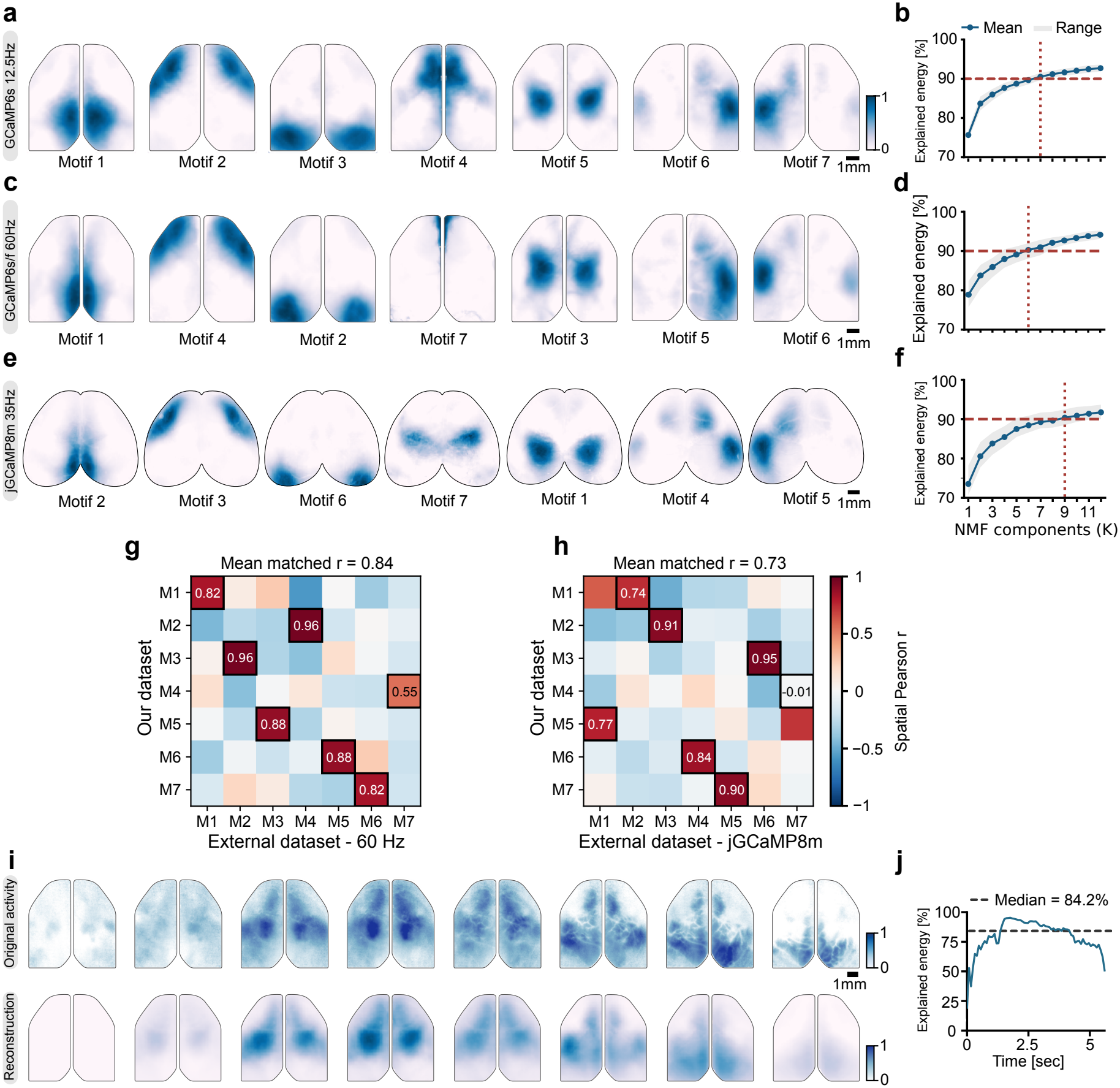
Recurring spatial motifs explain spontaneous cortical activity and are consistent across independent datasets. **(a)** Seven spatial motifs identified by non-negative matrix factorization (NMF) of event-averaged activity maps pooled across ten awake mice expressing GCaMP6s (12.5 Hz, N=3,027 events), displayed in their original component order. **(b)** Mean explained signal energy in held-out mice as a function of the number of NMF components (K), obtained from five random cross-validation splits (eight training and two held-out mice per split). Grey shading indicates the range across splits. Dashed red lines indicate the 90% explained-energy threshold and the minimum number of components required to reach it (K = 7). **(c, e)** Seven spatial motifs identified using the same NMF procedure in independent GCaMP6s/GCaMP6f (60 Hz, n=4 mice, N=568 events) and jGCaMP8m (35 Hz, n=4 mice, N=4,395 events) datasets, respectively, reordered according to their spatial correspondence with the motifs in (a). Labels retain the original component rankings based on their contribution to reconstructed activity. **(d, f)** Corresponding explained-energy curves for the 60 Hz and 35 Hz datasets, respectively, obtained using leave-one-mouse-out cross-validation. Dashed red lines indicate the 90% explained-energy threshold and the minimum number of components required to reach it. A similar number of components was required to achieve at least 90% mean explained signal energy across datasets (K = 7, 6 and 9 for the 12.5, 60 and 35 Hz recordings, respectively). For motif comparison, NMF was refitted independently to each dataset using seven components. **(g–h)** Spatial Pearson correlation matrices between the seven motifs extracted from the (g) 12.5 and 60 Hz and (h) 12.5 and 35 Hz datasets, computed within the intersection of the cortical masks. Motifs from each external dataset were independently matched to those in (a) by maximizing the sum of spatial correlations under a one-to-one assignment constraint. Components are displayed in their original order, with black rectangles and numerical values indicating matched pairs and their correlation. **(i)** Representative snapshots of spontaneous cortical activity from Fig. 2b (top) and their reconstruction using the seven spatial motifs shown in (a) (bottom). Non-negative component weights were estimated independently for each frame while keeping the spatial motifs fixed. **(j)** Frame-wise explained signal energy across the reconstructed event, with the dashed horizontal line indicating the median (84.2%).

**Extended Data Fig. 9.**
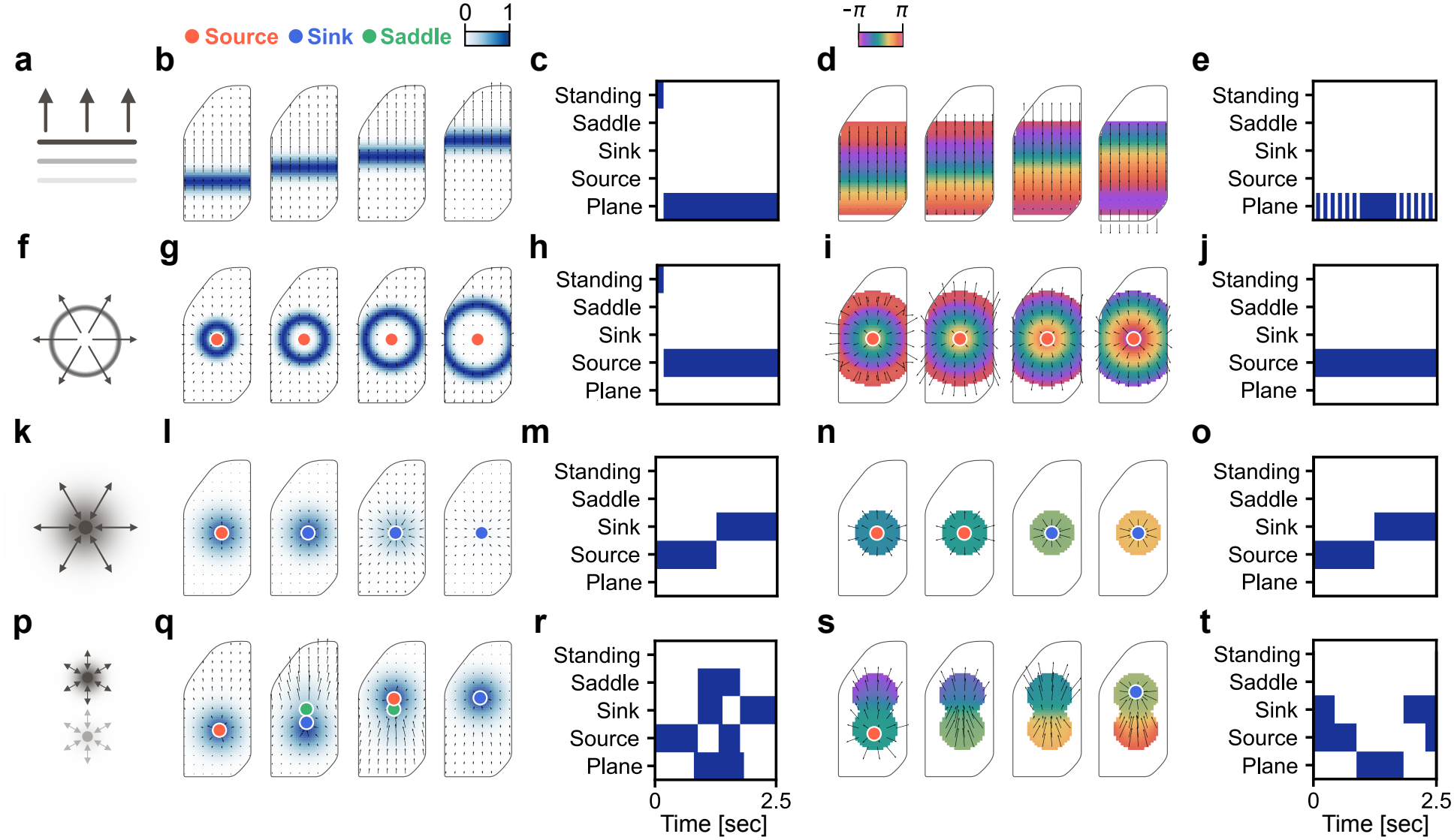
Flow-pattern classification in synthetic data. Flow-pattern classification (Methods) was applied to synthetic patterns, each presented in a separate row. **(a)** Schematic illustration of a plane wave pattern. **(b)** Four snapshots of activity illustrating the dynamics over time of the pattern in (a), with overlaid optical-flow vectors, calculated from the activity intensity. **(c)** Flow-pattern classifications calculated on the synthetic pattern intensity. **(d)** Hilbert-phase maps, calculated during the four snapshots in (b), with overlaid optical-flow vectors calculated from the Hilbert-phase. **(e)** Flow-pattern classification based on the Hilbert-phase. Coloured dots indicate sources (red), sinks (blue) and saddles (green). **(f–j), (k–o), and (p–t)** Same as (a-e) but for a radial wave, a stationary Gaussian activation and two sequential Gaussian activations, respectively. The four synthetic patterns are the same as in Fig. 3a, c, e, f, respectively. Notably, both the radial wave (f, h, j) and the stationary Gaussian (k, m, o) were classified as sources, with the latter subsequently classified as a sink. Additionally, sequentially activated stationary Gaussians were classified as plane waves during portions of the event using both activity-based and Hilbert-phase-based optical-flow analyses (r,t).

**Extended Data Fig. 10.**
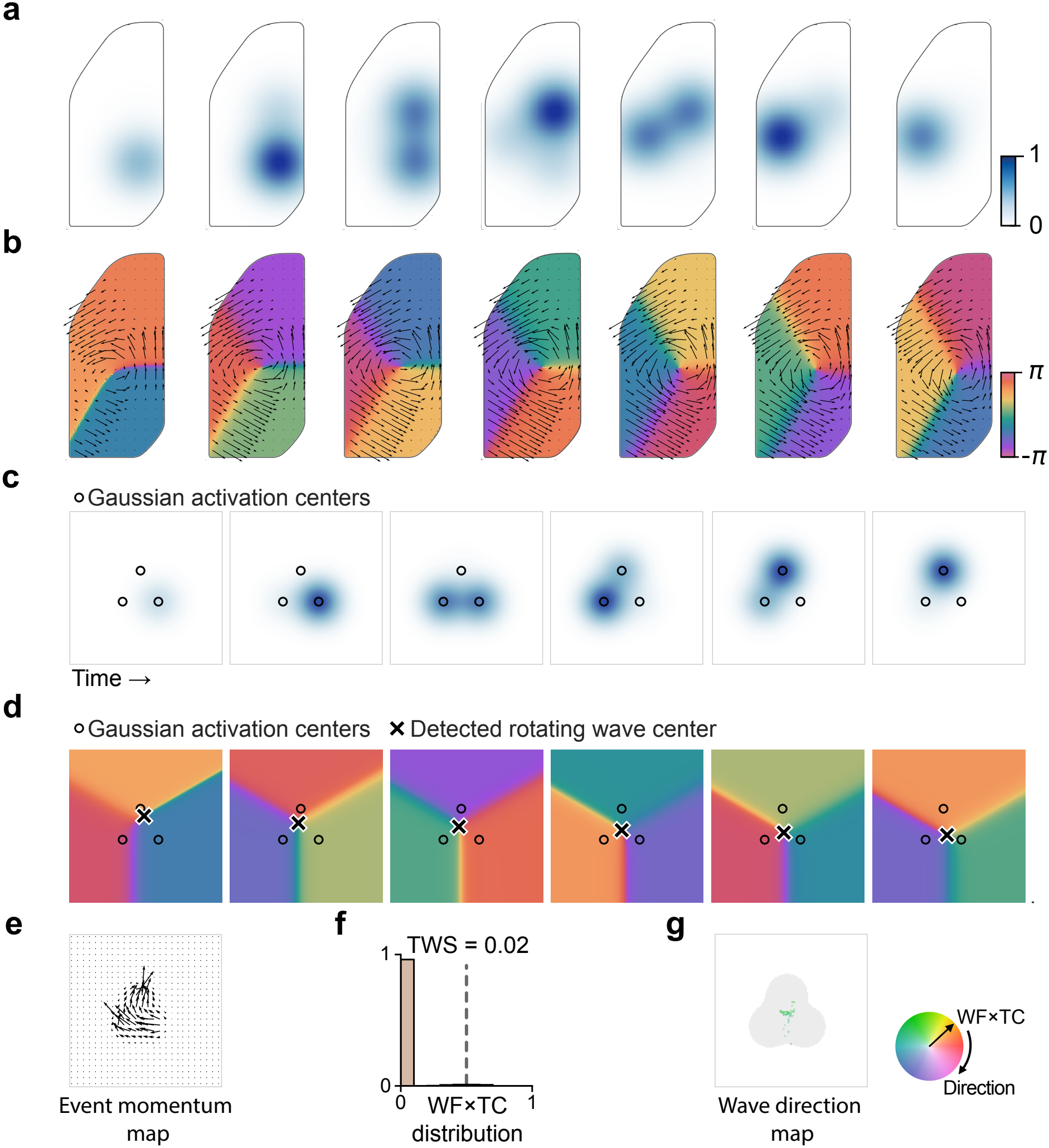
Phase-based analyses misidentify sequential activation of localized modules as rotating waves. **(a)** Representative frames showing sequential activation of spatially distinct cortical regions. **(b)** Corresponding Hilbert-phase maps overlaid with optical-flow vectors following 2–8 Hz bandpass filtering, revealing apparent propagation and rotational flow patterns. Optical flow estimates were adapted to account for the circular nature of phase values, defined on the interval (-*π* to *π*]. **(c)** Sequential activation of three Gaussian sources arranged at the vertices of a triangle, simulated at 35 Hz. Open circles indicate the Gaussian activation centers. **(d)** Corresponding Hilbert-phase maps following 2–8 Hz bandpass filtering, showing rotational patterns classified as rotating waves using previously published detection criteria^2^. Crosses indicate the detected rotating wave center. The emergence of these rotational patterns is consistent with the generation of monotonic spatial phase gradients between sequentially activated sources (Extended Data Fig. 11; Supplementary Information 1, Propositions 1–2). **(e–g)** Analysis of the same three-Gaussian simulation using our travelling wave detection framework, without bandpass filtering. **(e)** Event momentum map. **(f)** Distribution of pixel-wise *WF* × *TC* values, yielding a low travelling wave score (*TWS* = 0.02). **(g)** Corresponding wave direction map, showing sparse regions of detected wave propagation.

**Extended Data Fig. 11.**
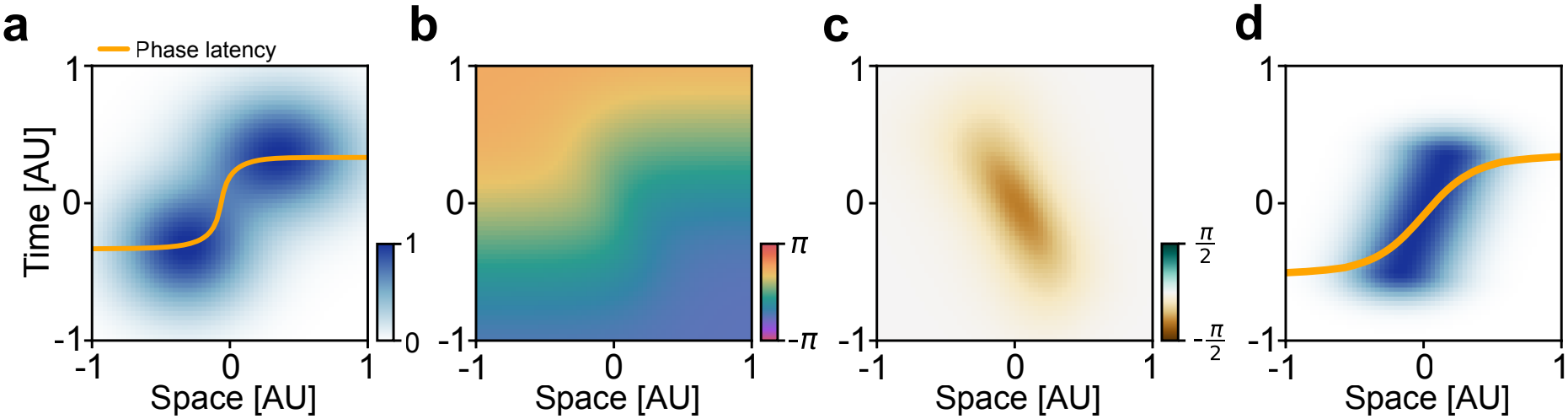
Sequential Gaussian activations generate wave-like phase gradients and phase-latency profiles. **(a)** Spatiotemporal activity profile of two sequential Gaussian activations with different spatial and temporal widths (blue), overlaid with the corresponding phase-latency profile (orange). **(b)** Corresponding Hilbert-phase representation, revealing strict spatial phase monotonicity between the Gaussian centres during the interval separating their activation times. **(c)** Spatial phase gradient of the sequential activation model in (a), further highlighting the nonzero gradient of constant sign within this region, as analytically demonstrated in Supplementary Information 1 (Proposition 2). **(d)** Spatiotemporal activity profile of a propagating Gaussian wave (blue), overlaid with its phase-latency profile (orange), illustrating the similarity to the phase-latency profile in (a), despite the distinct underlying spatiotemporal dynamics, consistent with the analytical results in Supplementary Information 1 (Proposition 3).

**Extended Data Fig. 12.**
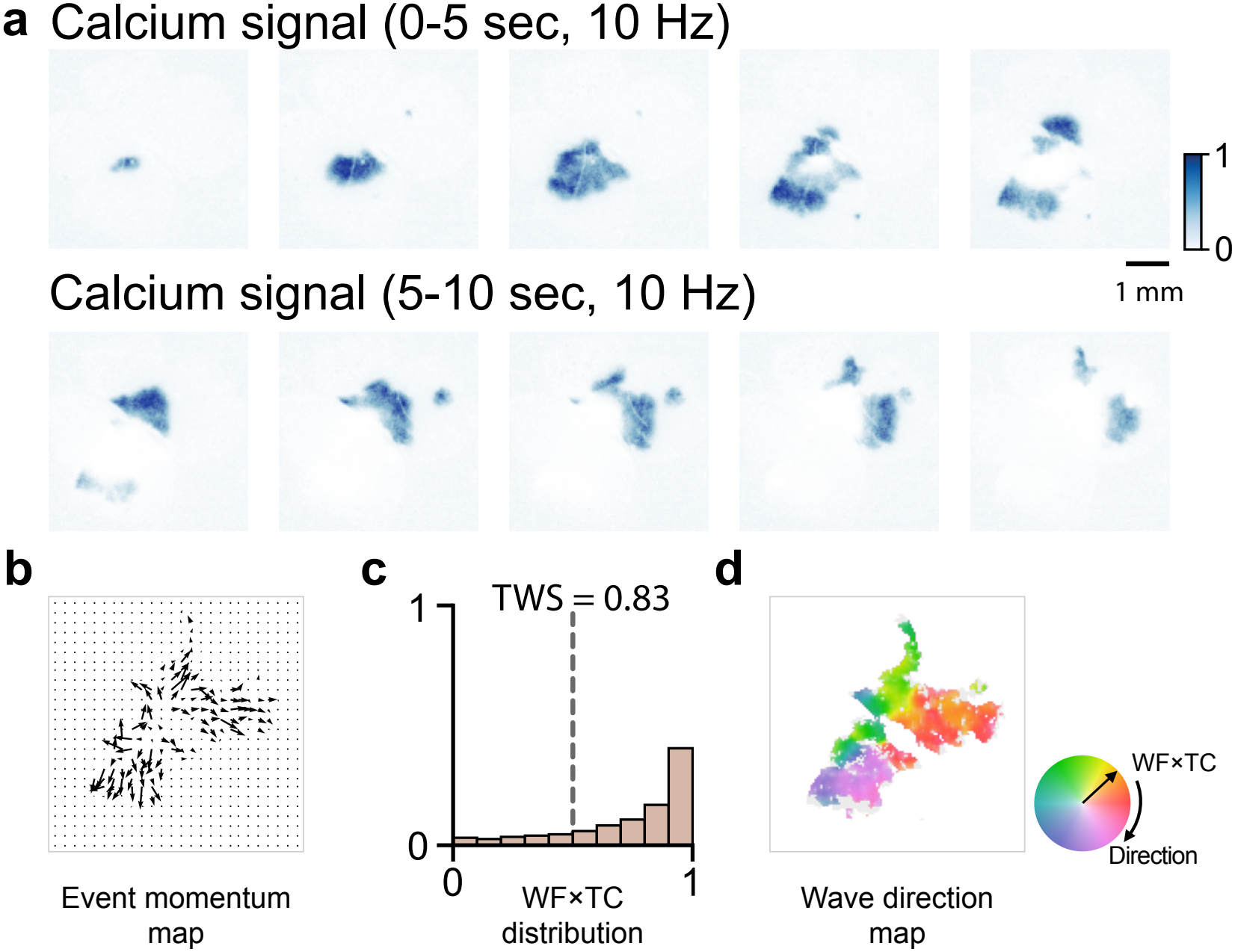
Second retinal wave example. **(a)** Ten consecutive calcium imaging frames of stage 1 retinal waves^48^ following ΔF/F and normalization to [0,1]. **(b)** Event momentum map. **(c)** Distribution of *WF* × *TC* values across active pixels. **(d)** Wave direction map. The event exhibited a high travelling wave score (*TWS* = 0.83), consistent with coherent wave propagation across the retina. (Supplementary video 19)

**Supplementary Video 1 Spontaneous cortical activity in an awake mouse**. Representative wide-field GCaMP6s calcium imaging event recorded at 12.5 Hz, corresponding to Fig. 2b,c. Activity is characterised by spatially localised activations that increase and subsequently decrease in intensity, with little evidence of coherent wave propagation (TWS = 0.02).

**Supplementary Video 2 Spontaneous cortical activity exhibiting a relatively high TWS**. Representative cortical activity event from Extended Data Fig. 4g. Despite its relatively high TWS, the event exhibits spatially isolated regions of apparent propagation rather than a continuous propagating wavefront.

**Supplementary Video 3 Apparent propagation during spontaneous cortical activity**. Wide-field calcium imaging of a spontaneous cortical activation exhibiting apparent posterior-to-anterior propagation from the visual cortex towards the frontal cortex. Despite the anteriorly directed event momentum map and classification of some frames as plane waves, the event exhibits spatially segregated activations and little evidence of coherent wave propagation (Extended Data Fig. 1f–k; TWS = 0.08).

**Supplementary Video 4 Simulated plane wave**. A continuously propagating plane wave generated using a translating Gaussian profile, corresponding to Fig. 3a. The wave exhibits coherent directional propagation and a near-maximal TWS.

**Supplementary Video 5 Simulated spiral wave**. A rotating wavefront generated using a FitzHugh–Nagumo reaction–diffusion model, corresponding to Fig. 3b. The wave exhibits spatially continuous and temporally coherent propagation.

**Supplementary Video 6 Simulated radial wave**. A radially expanding Gaussian wavefront propagating outwards from a central location, corresponding to Fig. 3c.

**Supplementary Video 7 Simulated radial wave with spatial discontinuities**. A radial wave with fixed spatial gaps mimicking signal obscuration by pial vessels in wide-field calcium imaging, corresponding to Fig. 3d. Wave detection remains robust despite these discontinuities.

**Supplementary Video 8 Simulated stationary Gaussian activation**. A spatially stationary Gaussian activation that gradually increases and subsequently decreases in intensity, corresponding to Fig. 3e. The activation exhibits no coherent wave propagation (TWS = 0).

**Supplementary Video 9 Simulated sequential activation of two stationary Gaussians**. Two spatially separated Gaussian activations with distinct activation times generate apparent directional propagation despite the absence of a continuous propagating wavefront (Fig. 3f; TWS = 0).

**Supplementary Video 10 Hilbert-phase representation of sequential Gaussian activations**. Sequential activation of two spatially stationary Gaussians generates continuous spatial phase gradients resembling those of a travelling wave, despite the absence of continuous propagation (Fig. 3f).

**Supplementary Video 11 Simulated sequential activation of three stationary Gaussians**. Three Gaussian sources arranged at the vertices of a triangle are activated sequentially. Activity exhibited little evidence of coherent wave propagation (Fig. 3g; TWS = 0.02).

**Supplementary Video 12 Apparent rotating waves in the Hilbert-phase representation of sequential modular activations**. Hilbert-phase dynamics of three sequentially activated Gaussian sources following 2–8 Hz bandpass filtering. Rotational phase patterns emerge despite the absence of a continuously propagating spiral wave (Fig. 3g; Extended Data Fig. 10a,b; Supplementary video 11).

**Supplementary Video 13 Simulated Gaussian activation with stationary and propagating components**. A Gaussian activation initially increases in intensity at a fixed location, subsequently propagates at constant velocity and finally decays at its terminal location. The combination of stationary and propagating components yields an intermediate TWS (Fig. 3h; TWS = 0.44).

**Supplementary Video 14 Spontaneous cortical activity recorded at 60 Hz**. Representative spontaneous cortical activity event from an independent wide-field GCaMP6s/GCaMP6f calcium imaging dataset acquired at 60 Hz. Despite the higher temporal sampling rate, the activity exhibits little evidence of coherent wave propagation (Fig. 4a).

**Supplementary Video 15 Spontaneous cortical activity recorded using jGCaMP8m at 35 Hz**. Representative spontaneous cortical activity event from an independent wide-field calcium imaging dataset acquired using the faster calcium indicator jGCaMP8m at 35 Hz. The activity exhibits little evidence of coherent wave propagation (Fig. 4b).

**Supplementary Video 16 Whisker-evoked cortical activity in an awake mouse**. Wide-field GCaMP6s calcium imaging at 25 Hz during unilateral whisker stimulation. Sensory stimulation elicits spatially localised activation in the contralateral cortex, with little evidence of coherent wave propagation (Fig. 4c).

**Supplementary Video 17 Travelling wave during cortical spreading depression**. Wide-field calcium imaging following experimental middle cerebral artery occlusion, corresponding to Fig. 4d. Activity exhibits a slowly propagating wavefront traversing the cortical surface. Recordings were temporally downsampled from 50 to 6.25 Hz for analysis.

**Supplementary Video 18 Travelling wave in the developing retina**. Ex vivo calcium imaging of spontaneous activity in an embryonic mouse retina, acquired at 10 Hz. Activity exhibits a spatially continuous propagating wavefront and a high TWS (Fig. 4e; TWS = 0.96).

**Supplementary Video 19 Additional example of a travelling wave in the developing retina**. Ex vivo calcium imaging of a stage 1 retinal wave exhibiting coherent propagation across the retina (Extended Data Fig. 12; TWS = 0.83).

**Supplementary Video 20 Spontaneous cortical activity measured using voltage imaging in an awake mouse**. Representative cortical activity event recorded using the genetically encoded voltage indicator chiVSFP Butterfly at 150 Hz. The event exhibits an intermediate degree of coherent wave propagation (Fig. 4f; TWS = 0.36).

**Supplementary Video 21 Travelling wave measured using voltage imaging under anaesthesia**. Representative cortical activity event recorded using the genetically encoded voltage indicator chiVSFP Butterfly at 150 Hz in an anaesthetised mouse. The event exhibits coherent wavefront propagation across the cortex (Fig. 4g; TWS = 0.71).

## Supplementary Information 1

Analytical derivation of Hilbert-phase gradients in non-propagating Gaussian activations.

### Proposition 1

Let *V* be the sum of two identical Gaussians centered at (*x*_0_, *t*_0_) and (−*x*_0_, −*t*_0_). Denote the *Hilbert Transform* of *V* over time by *H*(*V*), and the phase as 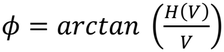 If *x*_0_, *t*_0_ ≠ 0, then:

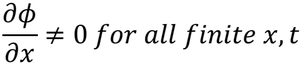

**Proof:** Define *V* as the sum of two Gaussians symmetrically centered around zero both in space and time with spatial width *σ*_*x*_ and temporal width *σ*_*t*_, i.e.:

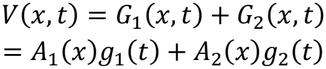

Where

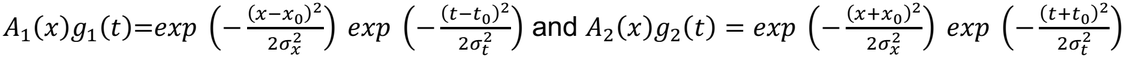

The *Hilbert transform H*_*t*_ over time:

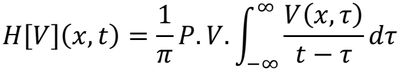

Since each Gaussian is separable in *x* and *t*, the linearity of the Hilbert transform gives:

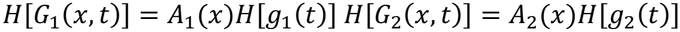

And the phase can be written as:

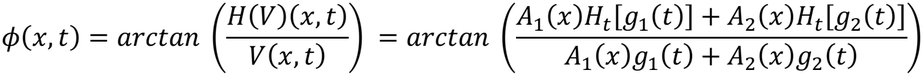

Derivative of the phase with respect to *x*:

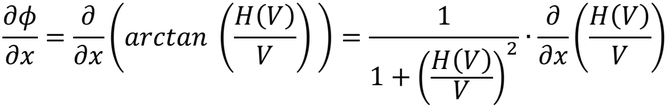

Since 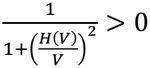, zeros of 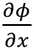 are exactly the zeros of 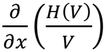

Expanding:

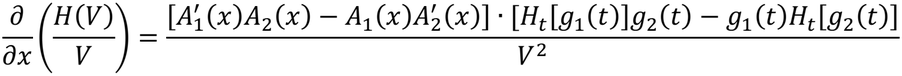

For the two Gaussians:

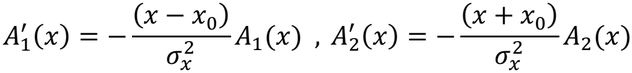

Therefore:

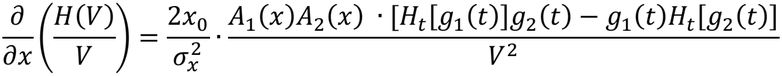

Since 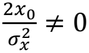 and *A*_1_(*x*)*A*_2_(*x*) ≠ 0 for all *x*, it follows that:

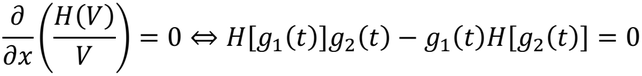

Hence, the spatial phase derivative vanishes if and only if:

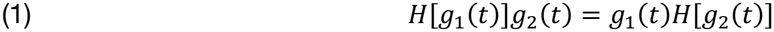

This implies that:

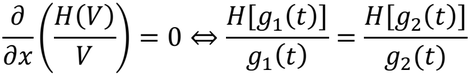

Substituting the Gaussian expressions gives:

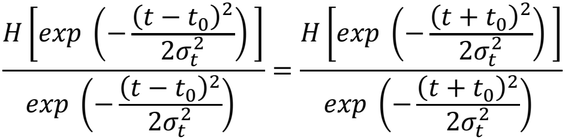

The *Hilbert Transform* of a Gaussian is given by:

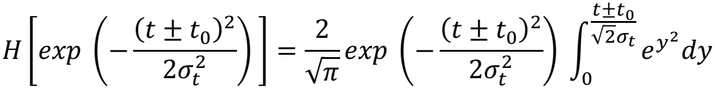

Therefore 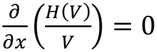 if and only if

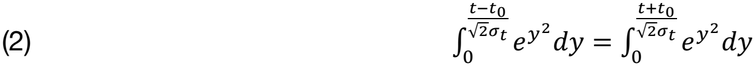

The function 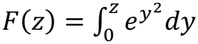 is strictly increasing since 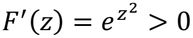, therefore equality (2) holds if and only if *t*_0_ = 0. Since *t*_0_ ≠ 0, equation (1) cannot be satisfied, and we obtain that

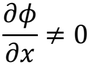

For all finite *x, t*.

Furthermore, since *F* is strictly increasing, it follows that

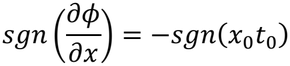

Thus, for any fixed *t*, the phase profile is strictly monotonic in space.

### Proposition 2

Let *V* be the sum of two Gaussians centered at (*x*_0_, *t*_0_) and (−*x*_0_, −*t*_0_) with spatial widths 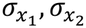 and temporal widths 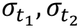. Denote the *Hilbert Transform* of *V* over time by *H*(*V*), and the phase as 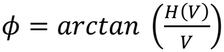.

Assuming that *x*_0_, *t*_0_ ≠ 0, 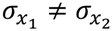 and 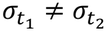, then:

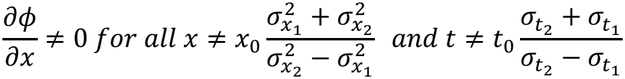

**Proof:** *V* is given by:

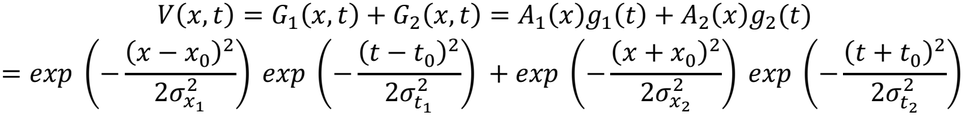

The derivative of *ϕ* with respect to *x*:

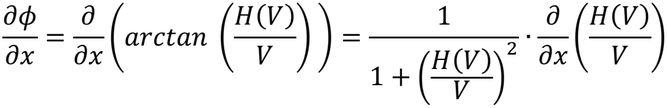

Since 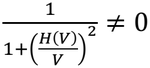, it holds that

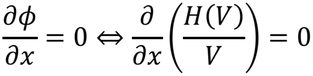

Expanding for the case of two different Gaussians:

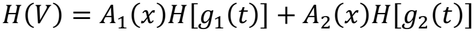

Hence:

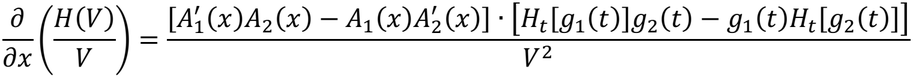

Where now:

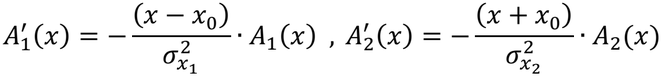

Therefore:

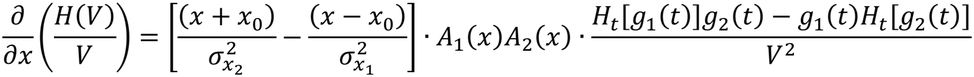

Since *A*_1_(*x*)*A*_2_(*x*) ≠ 0 for all finite *x*, we obtain that 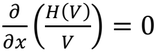 if and only if

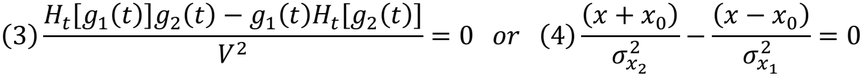

Equation (3) yields

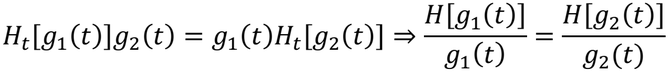

Therefore

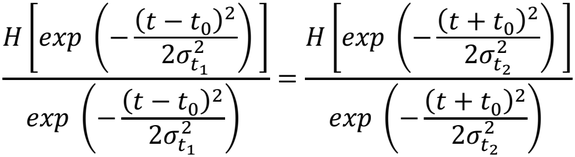

Since

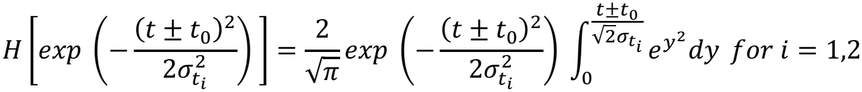

where *i* = 1 corresponds to the minus sign and *i* = 2 to the plus sign.

It follows that

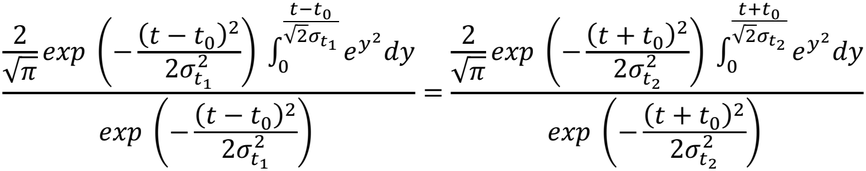

Thus

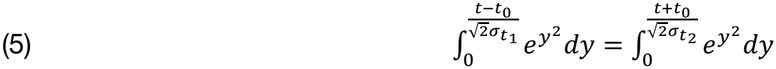

Since the function 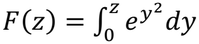 is strictly increasing because 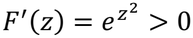, equality (5) holds if and only if:

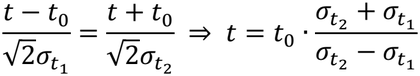

Where *t*_0_ ≠ 0 and 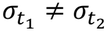

For the second case, equation (4) holds if:

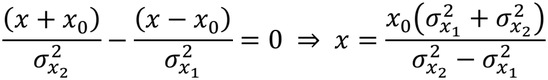

Hence

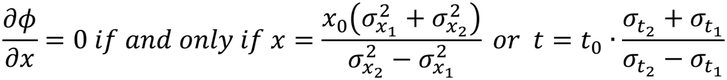

**Corollary:** Since 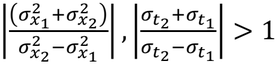 it follows that 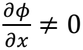 throughout the region |*x*| ≤ |*x*_0_| and |*t*| ≤ |*t*_0_|. Furthermore, by evaluating the signs of the spatial and temporal factors in the derivative, we obtain that throughout this region,

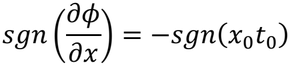

Thus, the spatial phase profile is strictly monotonic between the Gaussian centres throughout the temporal interval separating their activation centres, even when their spatial and temporal widths differ.

### Proposition 3

At points where both the spatial and temporal phase derivatives are nonzero, the phase-latency profile of two sequential Gaussian activations can be locally approximated to first order by that of a propagating Gaussian wave.

**Proof:** Consider a plane wave:

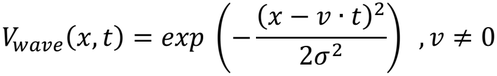

If 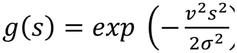 one can write:

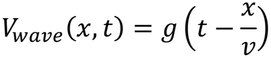

And the phase is

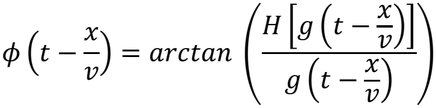

Hence the phase latency condition is

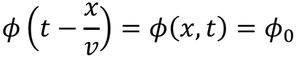

If *s*_0_ is a solution:

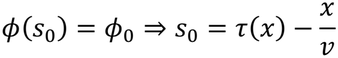

So, the phase latency of a plane wave is:

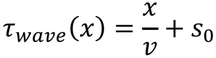

For two Gaussian activations:

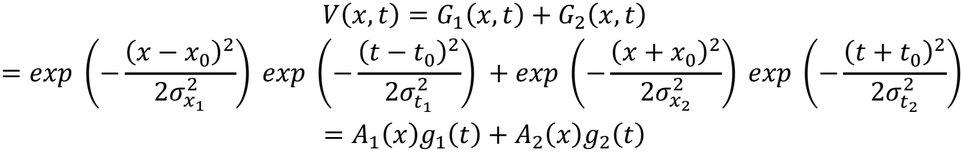

The phase is then:

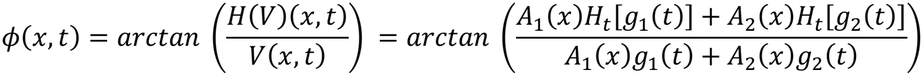

The phase latency condition is:

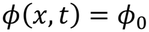

Meaning

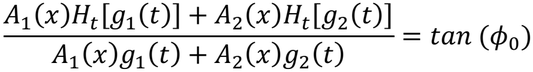

This is an implicit function of *τ*.

Assume there’s a point (*x*^*^, *t*^*^) satisfying *ϕ*(*x*^*^, *t*^*^) = *ϕ*_0_ and 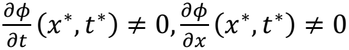 By the Implicit function theorem, there exists a neighborhood of *x*^*^ in which phase-latency curve exists as a smooth function

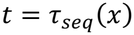

That holds

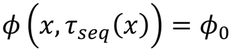

By the Implicit function theorem:

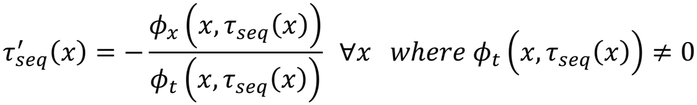

Since 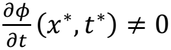 and 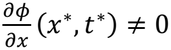, it follows that 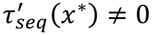. One can therefore set the propagation velocity of a plane wave to 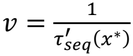.

By appropriately translating the plane wave in time, its phase-latency profile can be written as

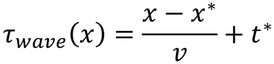

Hence

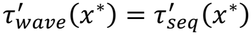

Therefore, by Taylor’s theorem:

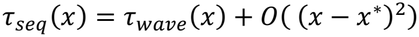

Thus, a propagating Gaussian wave and two sequential Gaussian activations can exhibit locally similar phase-latency profiles, despite their distinct underlying spatiotemporal dynamics.

## Notes

### Competing Interest Statement

The authors have declared no competing interest.

## References

1. Ren, C. & Komiyama, T. Characterizing Cortex-Wide Dynamics with Wide-Field Calcium Imaging. J. Neurosci. 41, 4160–4168 (2021).

2. Ye, Z. et al. Brain-wide topographic coordination of rotating waves. Science 392, eadx1369 (2026).

3. Liang, Y. et al. Complexity of cortical wave patterns of the wake mouse cortex. Nat. Commun. 14, 1434 (2023).

4. Rosenthal, Z. P. et al. Peripheral sensory stimulation elicits global slow waves by recruiting somatosensory cortex bilaterally. Proc. Natl. Acad. Sci. 118, e2021252118 (2021).

5. Sato, T. K., Nauhaus, I. & Carandini, M. Traveling Waves in Visual Cortex. Neuron 75, 218–229 (2012).

6. Mitra, A. et al. Spontaneous Infra-slow Brain Activity Has Unique Spatiotemporal Dynamics and Laminar Structure. Neuron 98, 297–305.e6 (2018).

7. Huang, X. et al. Spiral Wave Dynamics in Neocortex. Neuron 68, 978–990 (2010).

8. Muller, L., Reynaud, A., Chavane, F. & Destexhe, A. The stimulus-evoked population response in visual cortex of awake monkey is a propagating wave. Nat. Commun. 5, (2014).

9. Dugué, L. & Chavane, F. Traveling waves across scales: Different mechanisms but same canonical computation? eLife 14, e106753 (2025).

10. Ermentrout, G. B. & Kleinfeld, D. Traveling Electrical Waves in Cortex: Insights from Phase Dynamics and Speculation on a Computational Role. Neuron 29, 33–44 (2001).

11. Davis, Z. W., Muller, L., Martinez-Trujillo, J., Sejnowski, T. & Reynolds, J. H. Spontaneous travelling cortical waves gate perception in behaving primates. Nature 587, (2020).

12. Xu, Y., Long, X., Feng, J. & Gong, P. Interacting spiral wave patterns underlie complex brain dynamics and are related to cognitive processing. Nat. Hum. Behav. 7, 1196–1215 (2023).

13. Mohan, U. R., Zhang, H., Ermentrout, B. & Jacobs, J. The direction of theta and alpha travelling waves modulates human memory processing. Nat. Hum. Behav. 8, 1124–1135 (2024).

14. Townsend, R. G. & Gong, P. Detection and analysis of spatiotemporal patterns in brain activity. PLOS Comput. Biol. 14, e1006643 (2018).

15. Muller, L., Chavane, F., Reynolds, J. & Sejnowski, T. J. Cortical travelling waves: Mechanisms and computational principles. Nat. Rev. Neurosci. 19, 255–268 (2018).

16. Mountcastle, V. B. The columnar organization of the neocortex. Brain A J. Neurol. 120 (Pt 4, 701–722 (1997).

17. Harris, J. A. et al. Hierarchical organization of cortical and thalamic connectivity. Nature 575, 195–202 (2019).

18. Sporns, O. & Betzel, R. F. Modular Brain Networks. Annu. Rev. Psychol. 67, 613–640 (2016).

19. Mohajerani, M. H. et al. Spontaneous cortical activity alternates between motifs defined by regional axonal projections. Nat. Neurosci. 16, 1426–1435 (2013).

20. Thomas Yeo, B. T. et al. The organization of the human cerebral cortex estimated by intrinsic functional connectivity. J. Neurophysiol. 106, 1125–1165 (2011).

21. Wig, G. S. Segregated Systems of Human Brain Networks. Trends Cogn. Sci. 21, 981–996 (2017).

22. Fuertinger, S., Simonyan, K., Sperling, M. R., Sharan, A. D. & Hamzei-Sichani, F. High-frequency brain networks undergo modular breakdown during epileptic seizures. Epilepsia 57, 1097–1108 (2016).

23. Meunier, D., Lambiotte, R. & Bullmore, E. T. Modular and Hierarchically Modular Organization of Brain Networks. Front. Neurosci. 4, 11 (2010).

24. Shein-Idelson, M., Cohen, G., Ben-Jacob, E. & Hanein, Y. Modularity Induced Gating and Delays in Neuronal Networks. PLoS Comput. Biol. 12, (2016).

25. Orsher, Y. et al. Sequentially activated discrete modules appear as traveling waves in neuronal measurements with limited spatiotemporal sampling. eLife 12, RP92254 (2024).

26. Zhigalov, A. & Jensen, O. Perceptual echoes as travelling waves may arise from two discrete neuronal sources. NeuroImage 272, 120047 (2023).

27. Orczyk, J. J., Barczak, A., Costa-Faidella, J. & Kajikawa, Y. Cross Laminar Traveling Components of Field Potentials due to Volume Conduction of Non-Traveling Neuronal Activity in Macaque Sensory Cortices. J. Neurosci. 41, 7578–7590 (2021).

28. Sharon, O. et al. Human tau pathology is associated with lonely, nontraveling slow waves linked to memory impairment. Nat. Neurosci. 29, 2652–2658 (2026).

29. Ferezou, I., Bolea, S. & Petersen, C. C. H. Visualizing the Cortical Representation of Whisker Touch: Voltage-Sensitive Dye Imaging in Freely Moving Mice. Neuron 50, (2006).

30. Chen, Y., Palmer, C. R. & Seidemann, E. The relationship between voltage-sensitive dye imaging signals and spiking activity of neural populations in primate V1. J. Neurophysiol. 107, 3281–3295 (2012).

31. Berger, T. et al. Combined voltage and calcium epifluorescence imaging in vitro and in vivo reveals subthreshold and suprathreshold dynamics of mouse barrel cortex. J. Neurophysiol. 97, 3751–3762 (2007).

32. Wang, Y. et al. Subthreshold membrane depolarization powerfully engages intracellular calcium dynamics in the awake mammalian brain. 2026.03.05.709685 Preprint at 10.64898/2026.03.05.709685 (2026).

33. Townsend, R. G. et al. Emergence of Complex Wave Patterns in Primate Cerebral Cortex. J. Neurosci. 35, 4657–4662 (2015).

34. Afrashteh, N., Inayat, S., Mohsenvand, M. & Mohajerani, M. H. Optical-flow analysis toolbox for characterization of spatiotemporal dynamics in mesoscale optical imaging of brain activity. NeuroImage 153, (2017).

35. MacDowell, C. J. & Buschman, T. J. Low-Dimensional Spatiotemporal Dynamics Underlie Cortex-wide Neural Activity. Curr. Biol. 30, 2665–2680.e8 (2020).

36. Vanni, M. P., Chan, A. W., Balbi, M., Silasi, G. & Murphy, T. H. Mesoscale Mapping of Mouse Cortex Reveals Frequency-Dependent Cycling between Distinct Macroscale Functional Modules. J. Neurosci. 37, 7513–7533 (2017).

37. Cruddas, J., Pang, J. C. & Fornito, A. Cortical traveling waves in time and space: Physics, physiology, and psychology. Neuron 114, 985–1005 (2026).

38. Shi, L. et al. Global spatiotemporal synchronizing structures of spontaneous neural activities in different cell types. Nat. Commun. 15, 2884 (2024).

39. Gea-Banacloche, J. Chapter 12 - Waves in one dimension. in University Physics I: Classical Mechanics 279 (2019).

40. Hecht, E. Chapter 2 - Wave Motion. in Optics 18–45 (Pearson Education, Inc, Boston, 2017).

41. Horn, B. K. P. & Schunck, B. G. Determining optical flow. Artif. Intell. 17, 185–203 (1981).

42. Bruhn, A., Weickert, J. & Schnörr, C. Lucas/Kanade Meets Horn/Schunck: Combining Local and Global Optic Flow Methods. Int. J. Comput. Vis. 61, 211–231 (2005).

43. Saxena, S. et al. Localized semi-nonnegative matrix factorization (LocaNMF) of widefield calcium imaging data. PLOS Comput. Biol. 16, e1007791 (2020).

44. Lee, D. D. & Seung, H. S. Learning the parts of objects by non-negative matrix factorization. Nature 401, 788–791 (1999).

45. Xiao, D., Forys, B. J., Vanni, M. P. & Murphy, T. H. MesoNet allows automated scaling and segmentation of mouse mesoscale cortical maps using machine learning. Nat. Commun. 12, 5992 (2021).

46. Ayata, C. & Lauritzen, M. Spreading Depression, Spreading Depolarizations, and the Cerebral Vasculature. Physiol. Rev. 95, 953–993 (2015).

47. Basarsky, T. A., Duffy, S. N., Andrew, R. D. & MacVicar, B. A. Imaging Spreading Depression and Associated Intracellular Calcium Waves in Brain Slices. J. Neurosci. 18, 7189–7199 (1998).

48. Voufo, C. et al. Circuit mechanisms underlying embryonic retinal waves. eLife 12, e81983 (2023).

49. Ackman, J. B., Burbridge, T. J. & Crair, M. C. Retinal waves coordinate patterned activity throughout the developing visual system. Nature 490, (2012).

50. Zheng, J., Lee, S. & Zhou, Z. J. A transient network of intrinsically bursting starburst cells underlies the generation of retinal waves. Nat. Neurosci. 9, 363–71 (2006).

51. Leighton, A. H. et al. Somatostatin interneurons restrict cell recruitment to retinally driven spontaneous activity in the developing cortex. Cell Rep. 36, (2021).

52. Haziza, S. et al. Imaging high-frequency voltage dynamics in multiple neuron classes of behaving mammals. Cell 188, 4401–4423.e31 (2025).

53. Seidemann, E. et al. Calcium imaging with genetically encoded indicators in behaving primates. eLife 5, e16178.

54. Zhang, Y. et al. Fast and sensitive GCaMP calcium indicators for imaging neural populations. Nature 615, 884–891 (2023).

55. Slovin, H., Arieli, A., Hildesheim, R. & Grinvald, A. Long-Term Voltage-Sensitive Dye Imaging Reveals Cortical Dynamics in Behaving Monkeys. J. Neurophysiol. 88, 3421–3438 (2002).

56. Chavane, F. et al. Lateral Spread of Orientation Selectivity in V1 is Controlled by Intracortical Cooperativity. Front. Syst. Neurosci. 5, (2011).

57. Davis, Z. W., Busch, A., Steward, C., Muller, L. & Reynolds, J. Horizontal cortical connections shape intrinsic traveling waves into feature-selective motifs that regulate perceptual sensitivity. Cell Rep. 43, 114707 (2024).

58. Gonzales, D. L. et al. Touch-evoked traveling waves establish a translaminar spacetime code. Sci. Adv. 11, eadr4038 (2025).

59. Silasi, G., Xiao, D., Vanni, M. P., Chen, A. C. N. & Murphy, T. H. Intact skull chronic windows for mesoscopic wide-field imaging in awake mice. J. Neurosci. Methods 267, 141–149 (2016).

60. Valley, M. T. et al. Separation of hemodynamic signals from GCaMP fluorescence measured with wide-field imaging. J. Neurophysiol. 123, 356–366 (2020).

61. Couto, J. et al. Chronic, cortex-wide imaging of specific cell populations during behavior. Nat. Protoc. 16, 3241–3263 (2021).

62. Jia, H., Rochefort, N. L., Chen, X. & Konnerth, A. In vivo two-photon imaging of sensory-evoked dendritic calcium signals in cortical neurons. Nat. Protoc. 6, 28–35 (2011).

63. Bresenham, J. E. Algorithm for computer control of a digital plotter. in Seminal graphics: pioneering efforts that shaped the field, Volume 1 vol. Volume 1 1–6 (Association for Computing Machinery, New York, NY, USA, 1998).

64. Crouse, D. F. On implementing 2D rectangular assignment algorithms. IEEE Trans. Aerosp. Electron. Syst. 52, 1679–1696 (2016).

65. Smithson, M. & Verkuilen, J. A better lemon squeezer? Maximum-likelihood regression with beta-distributed dependent variables. Psychol. Methods 11, 54–71 (2006).

66. Rogers, J. M. & McCulloch, A. D. A collocation-Galerkin finite element model of cardiac action potential propagation. IEEE Trans. Biomed. Eng. 41, 743–757 (1994).

67. Schwalm, M. et al. Functional states shape the spatiotemporal representation of local and cortex-wide neural activity in mouse sensory cortex. J. Neurophysiol. 128, 763–777 (2022).

68. Bao, W. & Wu, J.-Y. Propagating Wave and Irregular Dynamics: Spatiotemporal Patterns of Cholinergic Theta Oscillations in Neocortex In Vitro. J. Neurophysiol. 90, 333–341 (2003).

